# Ancient protein modules link prokaryotic defense systems to eukaryotic innate immunity

**DOI:** 10.64898/2026.12.16.774688

**Authors:** Pengwei Li, Lingdong Shen, Qi Liu, Yijie Zhang, Cheng Tan, Jinren Ni

**Author notes:** Corresponding authors: Cheng Tan and Jinren Ni. These authors contributed equally (Pengwei Li, Lingdong Shen, Qi Liu).

## Abstract

Eukaryotic innate immune pathways share components with prokaryotic anti-phage defense systems, but sequence divergence obscures most of these remote homologies, leaving unresolved whether such links reflect inheritance of intact systems or the reuse of individual modules. Here, we addressed this by comparing predicted structures of approximately 23.7 million eukaryotic proteins with proteins from complete prokaryotic defense systems. Across 997 eukaryotic proteomes we identify 496,084 high-confidence candidate structural matches, recovering almost all previously reported cross-domain relationships and revealing hundreds of uncharacterized ones. Combining domain architecture, conserved residues and phylogenetic evidence, analyses of Veles, PD-T4-6 and CoCoNuT support their cross-domain links and potential prokaryotic ancestry, and show that the persistence of a protein module can predate the defense architecture in which it now occurs. Constrained phylogenies reveal heterogeneous bacterial affinities, with *Actinomycetes* as prominent contributor, indicating repeated recruitment. Deep homology between prokaryotic defense and eukaryotic immunity is therefore modular, and these matches provide a structure-based substrate for tracing relationships beyond the reach of sequence comparison.

## Introduction

Eukaryotic cell-autonomous innate immunity is increasingly understood to be assembled from molecular components with deep evolutionary roots^1–5^. Key antiviral sensors and effectors, including constituents of the cGAS–STING axis, viperins and NLR-associated pathways, have identifiable homologs in prokaryotic anti-phage defense systems such as CBASS, prokaryotic viperins and Avs systems^1,3,4,6–10^. These findings suggest that eukaryotes and prokaryotes draw on a shared and ancient repertoire of molecular domains for detecting and responding to viral threats^3,4,6^.

Yet the evolutionary relationships between immune proteins across the domains of life remain challenging to resolve^3,11^. Antiviral proteins evolve under strong selection and can undergo duplication, horizontal transfer and functional reassignment^3,12^, rapidly eroding sequence similarity. Many relationships therefore fall beyond the reliable range (typically <20-30% identity) of conventional sequence-based homology searches^13–16^. Although Hidden Markov Models (HMMs) profile-based methods can recover some remote homologs^1,17,18^, current cross-domain connections remain fragmented and limited. In addition, most existing cross-domain discoveries have primarily focused on potential intact system homologies^19^, but it is likely that the majority of homologies are already modular or fragmented^3^.

Protein structure offers a complementary readout of evolutionary relatedness, because folded architectures are often preserved long after primary sequences diverge^16,20^. However, structural similarity alone cannot reliably distinguish shared ancestry from convergent evolution, in which unrelated proteins independently converge to similar folds^21,22^. This ambiguity has limited the value of structural comparisons for evolutionary inference, and no study has yet integrated large-scale structural screening with phylogenetic validation to systematically evaluate cross-domain immune evolution across the eukaryotic proteomes.

To address this gap, we performed a systematic structure-guided search for evolutionary connections between prokaryotic defense proteins and eukaryotic proteomes. We generated monomeric structural models for 23,660,589 proteins from 993 EukProt species datasets and searched them against 18,757 representative proteins from DefenseFinder-curated complete prokaryotic defense systems. Structural comparisons successfully uncovered many well-known cross-domain evolutionary relationships, it also identified hundreds of unknown potential new relationships. We further combined structural matching with domain architecture evaluation, conserved residue inspection, functional annotation, and sequence- and structure-informed phylogeny to explore the unknown potential evolutionary relationships. Focused analyses on three defense systems with abundant eukaryotic homologs reveal their distinct evolutionary routes and modular characteristics. We then used constrained phylogenetic analyses to characterize the prokaryotic provenance of these eukaryotic protein modules. This multi-layered design allows us to distinguish broad fold-level similarity from relationships supported by additional evolutionary evidence, and to explore the contribution of specific microbial lineages.

## Results

### A structure resource spanning eukaryotic diversity

EukProt^23^ is a comprehensive database of genome-scale predicted protein sets designed to represent the broad phylogenetic diversity of eukaryotes. It integrates data from major eukaryotic supergroups and orphan lineages, providing broad taxonomic coverage (Fig. S1A). Version 3 contains more than 28 million protein sequences from 993 eukaryotic species. Each dataset is assigned to the unified UniEuk taxonomic framework with a unique, persistent identifier, reducing inconsistencies arising from taxonomic revisions and facilitating reproducible comparative analyses^1,24,25^. Therefore, we used EukProt as the basis for our eukaryotic protein structure resource, providing a consistent and publicly accessible resource for structural analyses across eukaryotic diversity (https://eukprot-structure-atlas.dyedplum2.chatgpt.site).

We predicted structures for all EukProt proteins using Protenix^26,27^, an open implementation of the AlphaFold3 (AF3)^26,28^. The Protenix developer reported comparable performance relative to AF3 across several evaluation metrics^27^. Of the 28 million proteins, 23,660,589 yielded structural models; predictions that failed because of excessive protein length or invalid sequence characters were excluded. We evaluated the resulting model quality across 30 major eukaryotic taxonomic groups (Fig. S1B, C). Overall, the models showed a broad range of predicted confidence, with a median pLDDT of 57.5 and median pTM of 0.40. More than 6.8 million models (29.0%) had mean pLDDT ≥ 70, including 350,341 models (1.5%) with pLDDT ≥ 90 (Fig. S1). Similarly, 8.9 million models (37.7%) had pTM ≥ 0.5, and 4.4 million (18.5%) had pTM ≥ 0.7, including 2.3 million (9.7%) with pTM ≥ 0.8. High-confidence structures were represented across the eukaryotic tree, supporting the use of the resource for lineage-resolved analyses (Fig. S1B, C).

### A reference atlas of prokaryotic defense proteins

To establish a reference set of prokaryotic defense proteins for subsequent structural comparisons and homology analyses, we downloaded 22,942 complete prokaryotic reference genomes from NCBI RefSeq (accessed 6 March 2026) and annotated defense systems using DefenseFinder^29,30^. Only defense genes (431,026) belong to complete defense systems (184,960) were retained for later analyses. These genes represented 255 defense system types, dominated by restriction–modification (R–M), CRISPR–Cas, Wadjet and Ceres systems (Fig. S2), together with a broad range of other defense mechanisms. The defense genes were clustered using MMseqs^31^ (see Methods), yielding 18,803 representative protein clusters, which were enriched in CRISPR–Cas and other diverse defense categories (Fig. 2A). We then predicted structures for the 18,803 representative proteins using Protenix, of which 18,757 yielded structural models (Fig. 2B); 46 failures were primarily associated with very long proteins. The defense structure set showed generally high predicted confidence (median pLDDT 75.7; median pTM 0.66), providing a reference for structure-based searches (Fig. 2A, B). 78.4% of models had pTM > 0.5 and 43.2% had pTM > 0.7. Similarly, 73.4% of models having a mean pLDDT > 70. pTM and pLDDT were strongly correlated (Spearman’s ρ = 0.69, p < 0.001), indicating broad agreement between global and local confidence estimates.

**Fig. 1.**
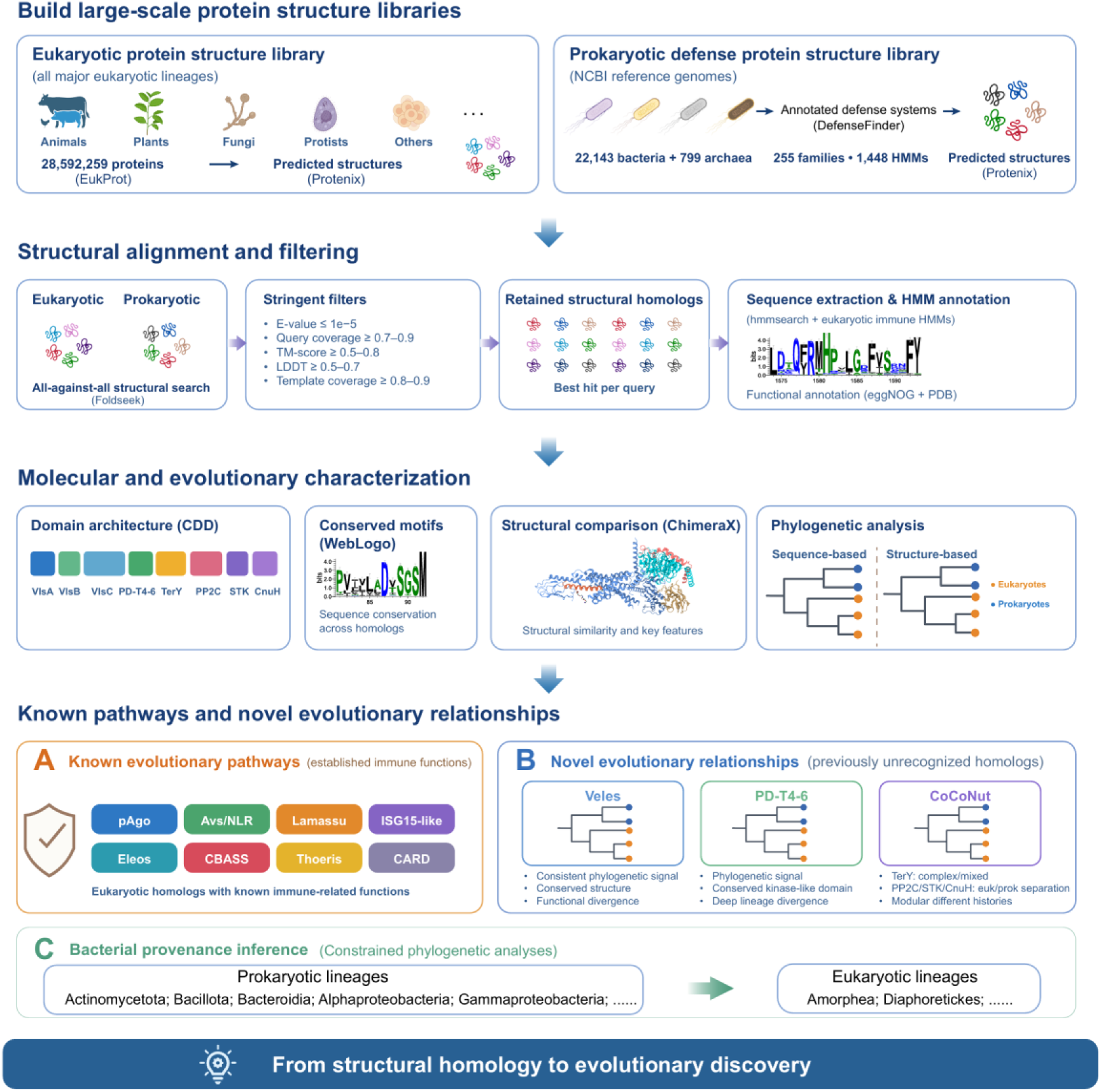
Overview of the study design. A structure-based screen identifies candidate matches between eukaryotic proteins and components of complete prokaryotic defense systems, followed by domain, motif, functional and phylogenetic analyses.

**Fig. 2.**
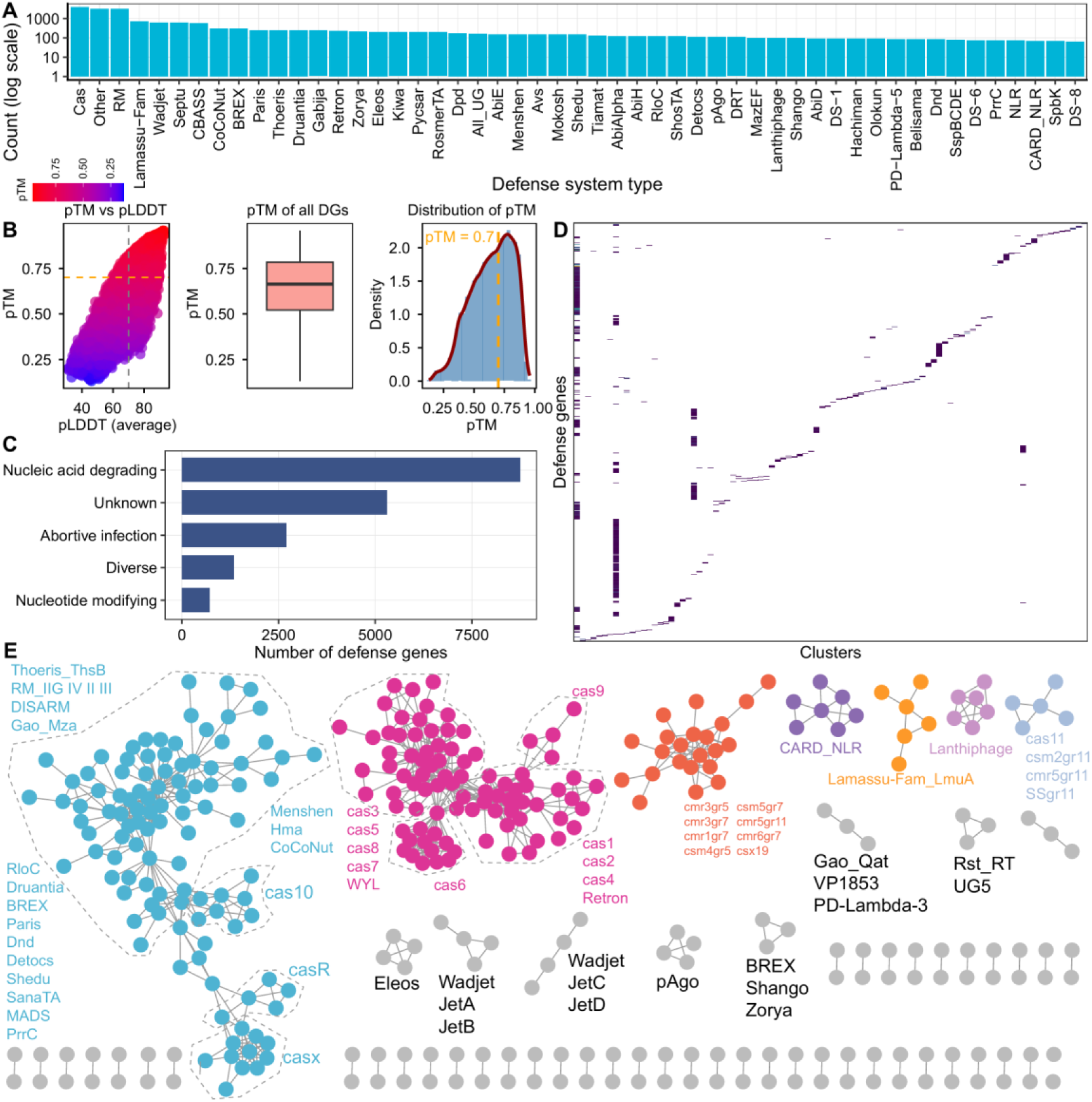
Sequence and structural characteristics of the prokaryotic defense gene database. (A) Distribution of the 18,803 defense proteins across defense system types. **(B)** Predicted structure quality of the representative defense proteins based on pLDDT and pTM. **(C)** Distribution of defense proteins across major defense mechanisms. **(D)** Clustering of defense-gene hidden Markov model (HMM) profiles based on sequence similarity. **(E)** Network representation of the HMM profile clusters shown in panel D. Each node represents a defense-gene HMM profile, and edges connect profiles whose annotated proteins share >30% sequence identity and >80% sequence coverage. For clarity, only representative profile names are labeled.

We next examined the functional composition and sequence relationships of the defense proteins. Defense mechanisms were dominated by nucleic-acid degradation (Fig. 2C), consistent with previous surveys^32,33^, whereas a substantial fraction was assigned to unknown mechanisms, highlighting the diversity of defense strategies that remain functionally unresolved. Notably, clustering the 431,026 defense proteins into 18,803 representative groups revealed extensive reuse of protein components across systems (Fig. 2D). To show the relationships among defense genes, we constructed a network in which each node represents a defense gene HMM profile and edges connect HMM profiles sharing at least one homologous protein based on MMseqs2 cluster (Fig. 2E). Among 875 defense-gene HMM profiles used in the network analysis, 367 (42%) were connected to other HMM profiles through shared proteins, forming 63 connected components, whereas 508 (58%) remained system-specific. The topology was dominated by two large components of 106 and 88 profiles (Fig. 2D, E): one enriched in restriction–modification (R–M), CBASS, Thoeris, and type III CRISPR–Cas modules, and the other composed almost entirely of type I CRISPR–Cas adaptive-immunity genes (*cas1*–*cas12*), which were interconnected through promiscuous core *cas* and reverse-transcriptase elements. These observations establish that prokaryotic defense architectures are assembled from a mixture of system-specific and widely reused protein modules^34,35^.

### Structural screening identifies widespread candidate cross-domain matches

Having established the eukaryotic and prokaryotic structural resources, we searched the eukaryotic structure resource against representative prokaryotic defense proteins using Foldseek^36^. Applying the reported reliable structure alignment criteria^37^ (E-value ≤ 1e-5, target coverage ≥ 0.7 and alignment TM-score ≥ 0.5) yielded 496,084 top-scoring candidate matches distributed across 989 of the 993 EukProt species datasets and all major eukaryotic supergroups (Fig. 3A). These candidates represented approximately 2.1% of the modeled eukaryotic proteins, with the largest numbers in TSAR (196,237), Obazoa (93,681), Archaeplastida (88,681), Amoebozoa (42,646) and Euglenozoa (34,789).

**Fig. 3.**
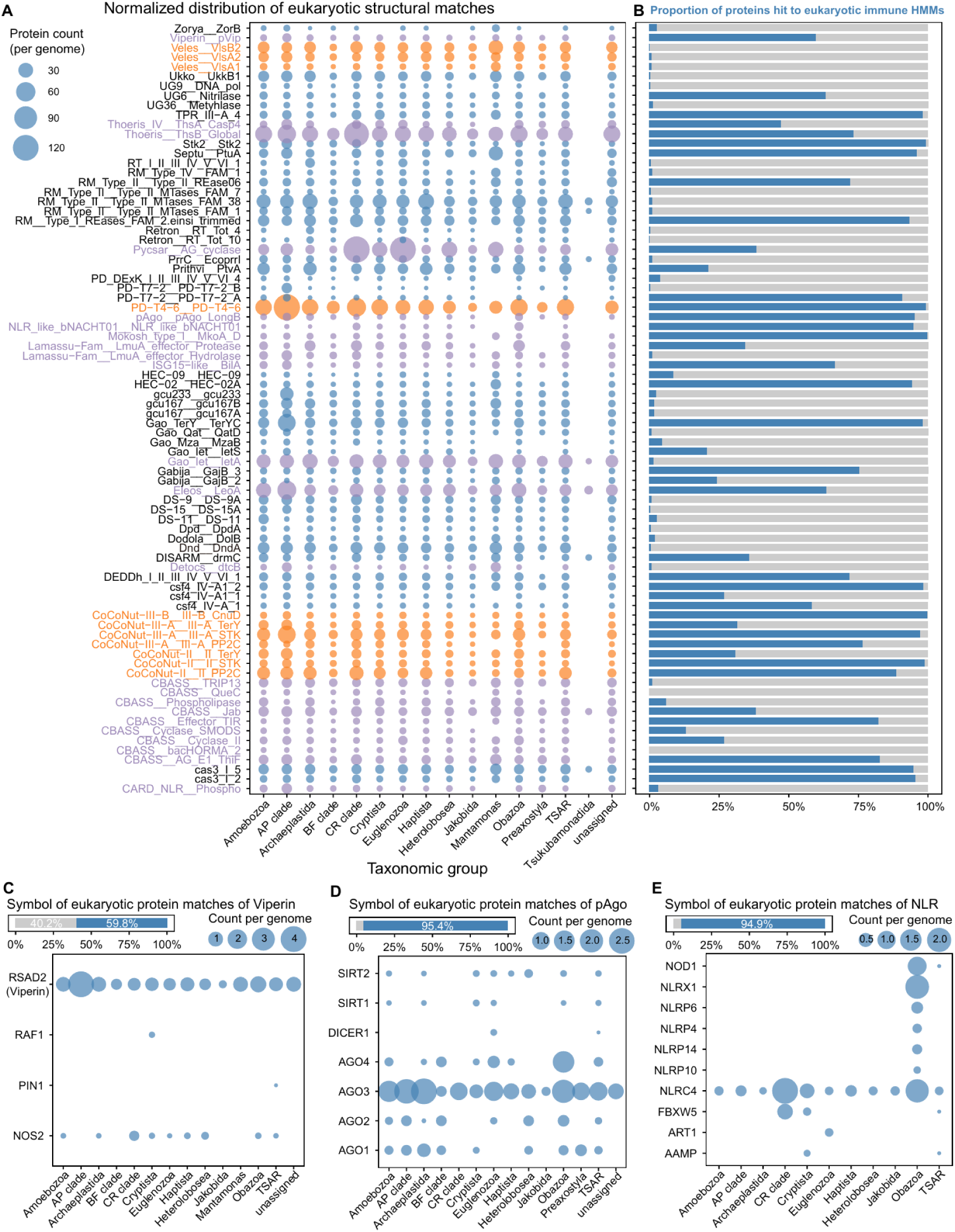
Structure-based comparisons reveal candidate eukaryotic matches to prokaryotic defense proteins. **(A)** Distribution of eukaryotic structural matches to prokaryotic defense proteins identified by structure-based comparison. Each row represents a prokaryotic defense-gene category, and each dot represents the corresponding eukaryotic matches detected within a eukaryotic taxonomic clade. Dot size is proportional to the number of matches, normalized by the number of genomes represented in the corresponding clade. For clarity, only the 80 most abundant defense-gene categories are shown. **(B)** Proportion of structurally identified eukaryotic matches assigned to eukaryotic immune-related hidden Markov model (HMM) profiles. **(C)** Functional annotation of eukaryotic proteins matching the prokaryotic antiviral protein viperin. **(D)** Functional annotation of eukaryotic proteins matching prokaryotic Argonaute (pAgo). **(E)** Functional annotation of eukaryotic proteins matching prokaryotic nucleotide-binding leucine-rich repeat (NLR) proteins. Eukaryotic proteins were identified by structure-based comparison with prokaryotic defense proteins and subsequently annotated using eukaryotic immune-related HMM profiles.

We next asked how many these structural matches corresponded to known eukaryotic immune-associated proteins (Fig. 3B). Following previous study^2^, curated eukaryote-specific immune-associated hidden Markov model profiles (euimHMMs; see Methods) assigned 219,025 candidates (44.2%), whereas other 277,059 (55.8%) lacked a confident assignment to a known eukaryotic immune-associated family. Annotation rates varied strongly among defense systems: PD-T4-6 (99.3%), Mokosh (96.7%) and pAgo (95.4%) matches were frequently associated with known immune proteins, whereas Gao-Iet (2.1%), Detocs (2.2%) and Veles (0.5%) matches were rarely annotated (Fig. 3B). Thus, the structural screen recovered both established immune relationships and a large pool of structurally related but currently uncharacterized proteins which may represent new immune findings in eukaryotes.

The structural screen recovered reported evolutionary relationships^3^ involving viperins^8^, pAgo^38^, Avs/NLR-associated proteins^10,39^, Lamassu^19^, ISG15-like proteins^3,40^, Eleos^19^, CBASS^1,41^, Thoeris^6^, and CARD-containing systems^1^ (denoted with purple color in Fig. 3A). EuimHMMs annotation further enabled identification of their corresponding eukaryotic protein families and their distributions across lineages (Fig. 3C–E). For example, the primary eukaryotic counterparts identified for viperin, pAgo, and NLR-related systems included RSAD2, AGO-family proteins and NLRC4, respectively (Fig. 3C–E). These recoveries provide a benchmark for the structural search while extending the candidate space beyond previously characterized relationships. In addition, differences in the distribution of these matches also provide clues to their evolutionary histories. For example, NLRC4 occurs broadly across the sampled eukaryotic lineages, whereas NOD1, NLRX1, NLRP6, NLRP4, NLRP14 and NLRP10 were detected only in Obazoa (Fig. 3E). Such distribution implies lineage-specific diversification of NLR-related proteins, although the observed taxonomic distribution alone does not establish the timing or mechanism of their emergence^42^.

We also assessed whether the major abundance patterns were robust to structure-quality filtering (Fig. S3). Restricting the analysis to monomeric models with mean pLDDT > 70 and pTM > 0.5 retained 341,524 of the 496,084 matches (68.8%), and gene-level numbers before and after filtering were strongly correlated (Spearman’s ρ=0.966, Fig. S3A). Moreover, 74 of the 80 most abundant genes were retained among the top 80 after filtering. These results indicate that the major patterns of structural alignment screen were not strongly dependent on the monomeric structure-quality filtering criteria.

### Candidate relationships differ in evolutionary support

Candidate eukaryotic matches were detected for 588 defense gene spanning 175 of the 255 defense system families (68.6%), substantially expanding the number of defense genes with potential eukaryotic counterparts reported previously^1,3,4,6,19,34^. Restriction-modification (R–M; 60,133), CoCoNuT (47,876), Thoeris (38,722), PD-T4-6 (38,573) and CBASS (25,223) accounted for a large fraction of the candidate matches, whereas most other defense families contributed relatively few candidates and 80 families yielded no detectable matches (Fig. 3A). Because intact R–M and CRISPR–Cas architectures are not generally regarded as homologous to eukaryotic immune systems^3^, abundant matches to them (Fig. S3) suggest an important implication (Supplementary Texts): some defense proteins can contain ancient, widely reused folds and showed moderate structural similarity despite low sequence identity (Fig. S3G)^43–46^.

More generally, the candidate matches provide starting points rather than definitive evidence for evolutionary relationships. Several evolutionary scenarios could produce structural similarity between eukaryotic proteins and prokaryotic defense proteins, including vertical inheritance (ortholog) from an ancestral population before the last eukaryotic common ancestor (LECA), subsequent duplication and functional divergence (paralogs), horizontal gene transfer (xenologs), or convergent evolution^17,47^. Distinguishing among these possibilities requires independent evidence. We therefore focused on three defense systems with abundant candidate structural matches (low sequence identity, Fig. S4) but no known evolutionary relationships between their prokaryotic and eukaryotic components: Veles, PD-T4-6 and CoCoNuT (orange in Fig. 3A). These systems differ in component organization and in the phylogenetic distribution of their eukaryotic matches, providing complementary cases to assess whether cross-domain evolutionary signals can be retained at the level of individual protein modules, intact defense systems, or both.

### Eukaryotic Veles matches show functional repurposing or unknown immune pathway

Veles comprises VlsA, VlsB and VlsC (Fig. 4A)^34^. All three components had substantial structural matches in eukaryotes. Domain annotation revealed broadly conserved domain architectures for VlsB and VlsC, with WecE and LMWPTP domains, respectively, represented in both the prokaryotic proteins and their eukaryotic matches (Fig. 4B). In contrast, VlsA showed a different pattern: the prokaryotic protein was enriched in a PRK12767 domain, whereas its eukaryotic matches were predominantly annotated with an AccC (biotin carboxylase) domain (Fig. 4B). Nevertheless, multiple sequence alignments revealed conserved motifs and key residues in the corresponding proteins (Fig. 4C). Structural comparisons further supported conservation of the overall protein fold, although the structural similarity between VlsA and its eukaryotic matches was weaker than that observed for VlsB and VlsC (Fig. 4D).

**Fig. 4.**
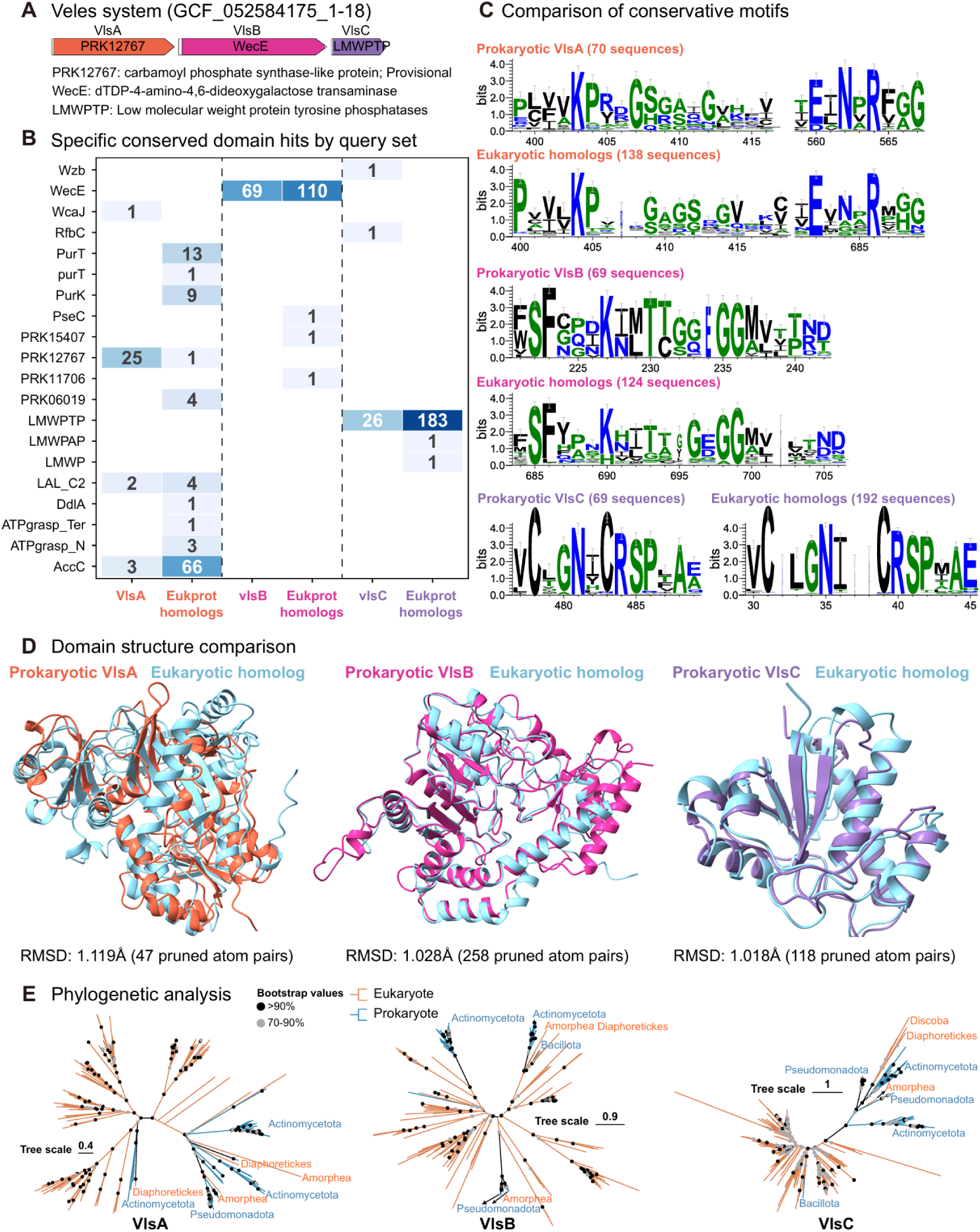
Multi-level conservation analyses of Veles and its eukaryotic matches. **(A)** Representative operon architecture of the prokaryotic Veles system. **(B)** Conserved domain annotations of prokaryotic Veles proteins and their corresponding eukaryotic matches. **(C)** Comparison of conserved sequence motifs between prokaryotic proteins and their eukaryotic matches. **(D)** Structural comparison of prokaryotic Veles proteins and their corresponding eukaryotic matches. **(E)** Unrooted phylogenetic trees of prokaryotic Veles proteins and their corresponding eukaryotic matches. Selected taxonomic identities are indicated.

Phylogenetic reconstruction of VlsA, VlsB and VlsC using alternative sequence-alignment and tree-inference strategies consistently recovered substantial lineage-level separation between eukaryotic and prokaryotic sequences, together with localized intermixing between the two domains (Fig. 4E, Fig. S5–S10). In addition, the overall topology was also recovered in structure-based phylogenies (Fig. S6, S8, S10), which use structural information rather than amino-acid sequence similarity, they provide complementary evidence for the observed relationships^48^. The three component trees also showed recurring associations between particular prokaryotic lineages (Fig. 4E), especially Pseudomonadota, Actinomycetota and Bacillota, and eukaryotic lineages such as Diaphoretickes, Amorphea and Discoba. These associations may reflect shared evolutionary histories or historical exchange^24,25^. And the component trees suggest that VlsA, VlsB and VlsC have experienced distinct evolutionary histories following their divergence. The persistence of structurally related proteins across both life domains despite extensive sequence divergence (< 20% identity, Fig. S4) is consistent with long-term conservation of structural constraints, whereas differences among the component topologies are compatible with lineage-specific diversification and potentially independent recruitment or exchange of individual components (Fig. 4E).

**Fig. 5.**
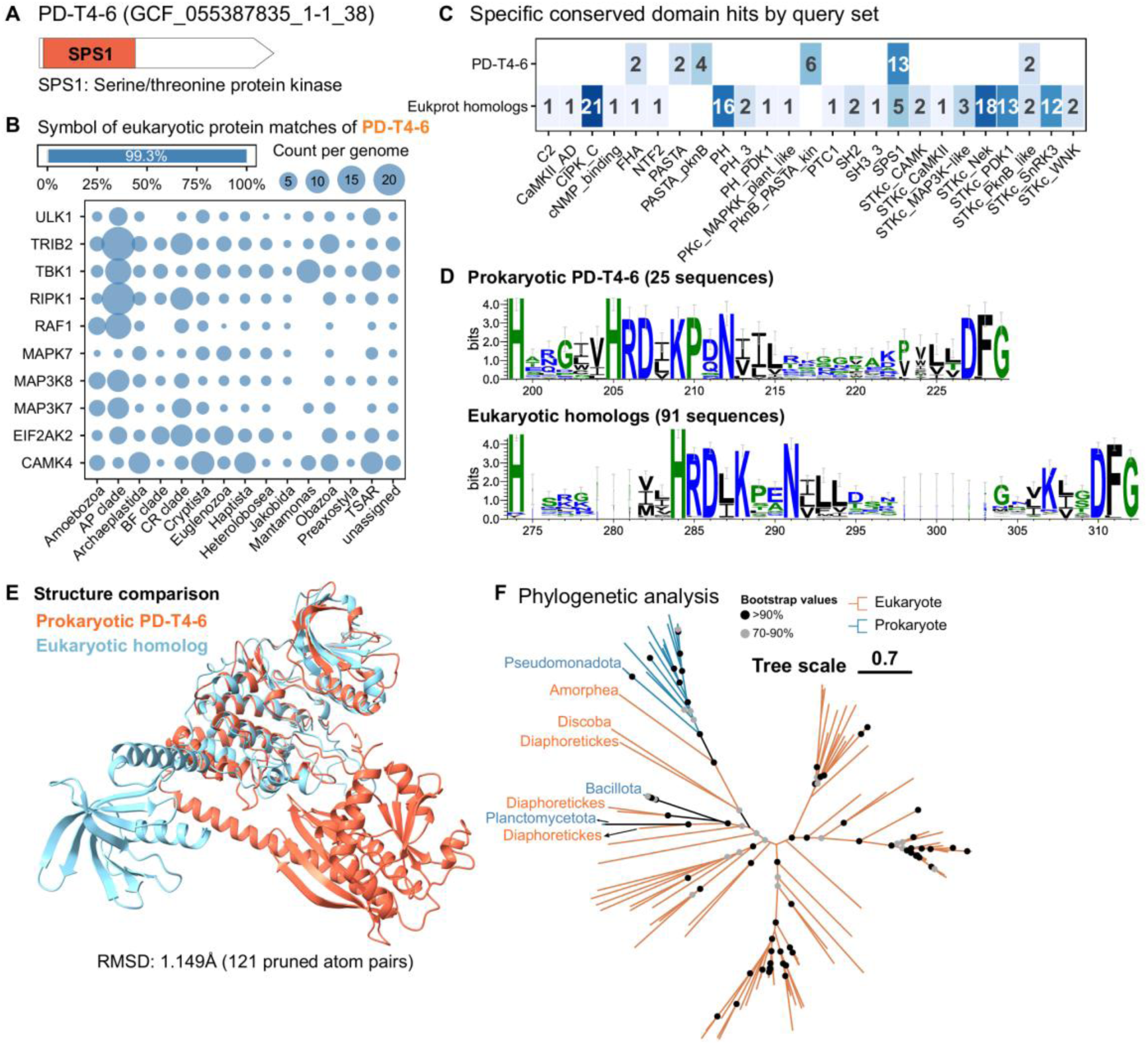
Multi-level conservation analyses of PD-T4-6 and its eukaryotic matches. **(A)** Representative operon architecture of the prokaryotic PD-T4-6 system. **(B)** Eukaryotic protein annotations based on euimHMM profiles. **(C)** Conserved domain annotations of the prokaryotic PD-T4-6 protein and its corresponding eukaryotic matches. **(D)** Comparison of conserved sequence motifs between the prokaryotic protein and its eukaryotic matches. **(E)** Structural comparison of the prokaryotic PD-T4-6 protein and its corresponding eukaryotic matches. **(F)** Unrooted phylogenetic tree of the prokaryotic PD-T4-6 protein and its corresponding eukaryotic matches. Selected taxonomic identities are indicated.

**Fig. 6.**
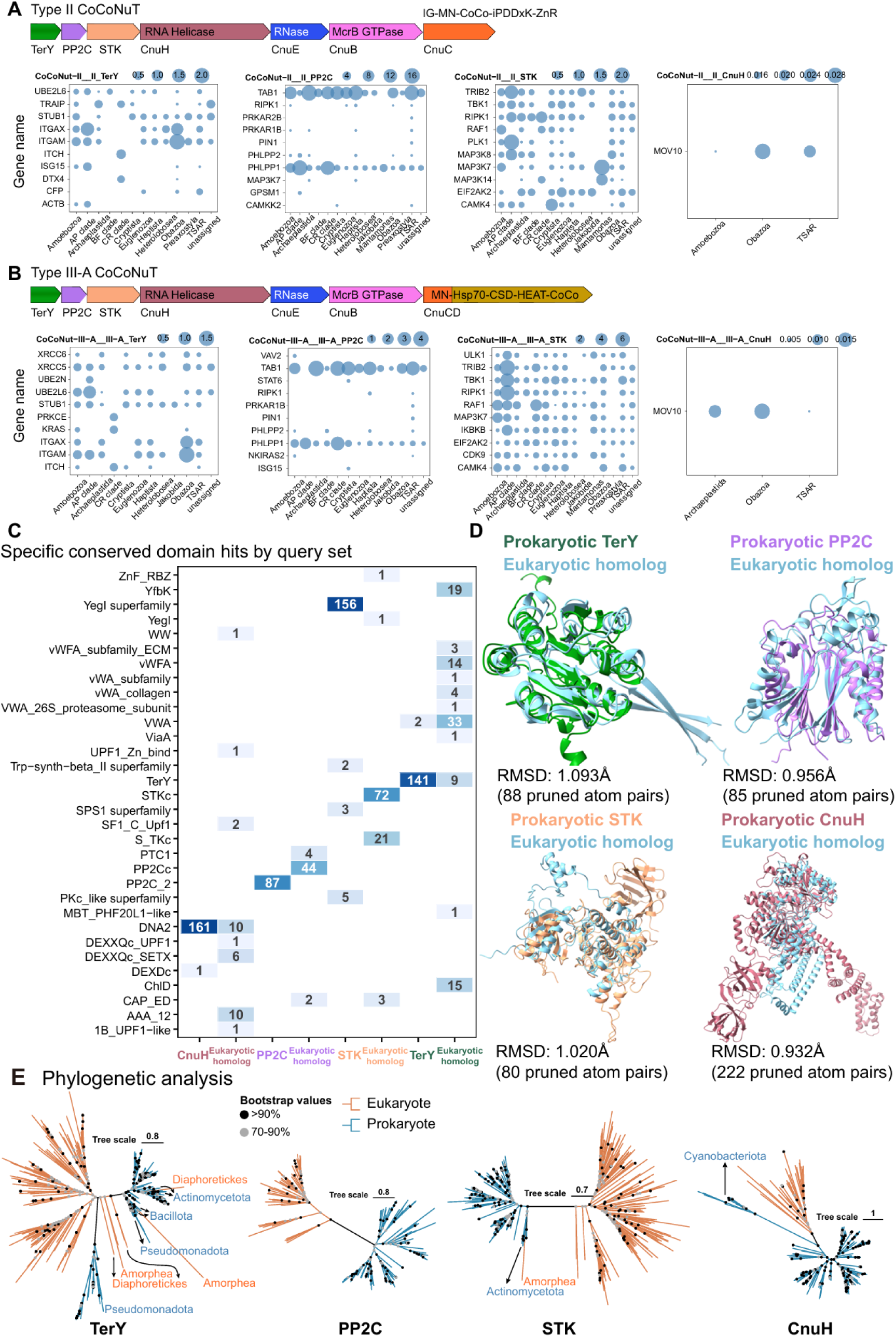
Multi-level conservation analyses of CoCoNuT and its eukaryotic matches. (A, **B)** Representative operon architectures of prokaryotic type II and type III-A CoCoNuT systems, respectively. Eukaryotic protein annotations based on euimHMM profiles are also shown. **(C)** Conserved domain annotations of prokaryotic CoCoNuT proteins and their corresponding eukaryotic matches. **(D)** Structural comparison of prokaryotic CoCoNuT proteins and their corresponding eukaryotic matches. **(E)** Unrooted phylogenetic trees of prokaryotic CoCoNuT proteins and their corresponding eukaryotic matches. Selected taxonomic identities are indicated.

Functional annotations further indicated substantial divergence between Veles-associated eukaryotic matches and their bacterial defense counterparts. Only 0.5% of Veles-associated eukaryotic matches were assigned to the curated eukaryotic immune HMM collection (Fig. 3B). EggNOG annotations of VlsA1/VlsA2 matches included proteins involved in nucleotide metabolism, amino-acid metabolism and other cellular functions (Fig. S11A), whereas VlsB-associated proteins were frequently annotated as metabolic enzymes. VlsC matches yielded fewer informative functional assignments. Structure-based searches against PDB (Protein Data Bank) provided additional functional annotations (Fig. S11B), but did not reveal a dominant eukaryotic immune-associated protein family. Thus, despite recognizable structural relationships across life domains, the functional annotations do not indicate broad conservation of immune-associated functions in eukaryotes. These observations are compatible with functional repurposing, uncharacterized immune roles or recruitment of older metabolic proteins into bacterial defense; distinguishing among these scenarios will require further investigations.

### PD-T4-6 shows deep conservation of a single defense-associated protein scaffold

Unlike the multi-component Veles system, PD-T4-6 is represented by a single protein containing an SPS1 domain^49^ (Fig. 5A), allowing its structural and evolutionary history to be examined without the additional complexity introduced by component exchange. Structure/domain/motif-level comparisons supported conservation of the core protein architecture and key residues between PD-T4-6 and its eukaryotic matches (Fig. 5C–E) despite sequence-level diversification (< 20% identity, Fig. S4). Kinase-like domains were prominent in both groups, although the specific kinase families varied substantially (Fig. 5C). Most eukaryotic matches (99.3%) received curated eukaryotic immune HMMs assignments (Fig. 5B), which include TBK1^50,51^, ULK1^52^, RIPK1^53^ and EIF2AK2^54^, all have established roles in immune and stress-response pathways. These observations support substantial conservation of the underlying protein structure and function.

Sequence-based phylogenies consistently separated eukaryotic and prokaryotic proteins into major lineage-specific groups, with limited inter-domain intermixing (Fig. 5F). This organization was maintained under alternative alignment and phylogenetic-inference procedures (Fig. S12). Structure-based phylogenies recovered the broadly similar topology (Fig. S13), providing complementary support. Together with the conserved architecture and immune-associated annotation, these results are consistent with long-term conservation of an ancestral protein scaffold followed by lineage-specific diversification (Fig. 5F). A subset of eukaryotic sequences from Amorphea, Discoba and Diaphoretickes occurred near prokaryotic branches in the phylogeny (Fig. 5F), suggesting the possible inherit from particular prokaryotic sequence groups (Pseudomonadota or Bacillota). Amorphea and Diaphoretickes were two expansive eukaryotic clades considered to emit from either the first or the second bifurcation in the evolution of eukaryotes^55,56^. Thus, although we did not attempt to explicitly reconstruct the LECA gene set, PD-T4-6 matches were likely to have had an ancestor in the LECA.

### CoCoNuT reveals modular rather than system-level conservation

CoCoNuT^57^ provided a third evolutionary pattern. We examined four components associated with CoCoNuT architectures—TerY, PP2C, STK and CnuH—to determine whether their eukaryotic matches shared a common evolutionary history (Fig. 6A, B). TerY exhibited the most complex phylogenetic pattern among the CoCoNuT components. Sequence- and structure-based trees both recovered substantial representation of eukaryotic and prokaryotic sequences throughout the phylogeny, with recurrent intermixing between the two domains (Fig. 6E, Fig. S14, S15). This pattern contrasts with the clearer life domain-level separation observed for PP2C, STK and CnuH (Fig. 6E, Fig. S16–19). Together with the conserved structural relationship detected by the structure-guided search (Fig. 6C, D, Fig. S20), the TerY topology is consistent with a more complex history involving long-term conservation of the protein scaffold, lineage-specific diversification and potentially historical exchange between lineages.

PP2C and STK showed broadly similar evolutionary patterns (Fig. 6C, D). For PP2C, both independent sequence-based trees displayed pronounced separation between eukaryotic and prokaryotic sequences, with the two groups occupying largely distinct regions of the phylogeny (Fig. 6E, Fig. S16). The corresponding structural phylogeny retained this major lineage organization despite using structure-derived rather than sequence-derived relationships (Fig. S17). STK showed a similar pattern. Both sequence-based reconstructions recovered large eukaryotic- and prokaryotic-enriched groups, and the structural tree preserved the same broad domain-level organization (Fig. 6E, Fig. S18). The repeated recovery of this separation using both sequence- and structure-based analyses is consistent with deep divergence between the two sequence groups and provides little support for extensive lineage exchange.

CnuH showed another clear life domain-level phylogenetic pattern. In both sequence-based trees, prokaryotic matches occupied the major lower portion of the phylogeny, whereas eukaryotic matches formed a distinct lineage in the upper portion (Fig. 6E, Fig. S19). The same broad organization was retained in the structure-based tree (Fig. S19C). This pattern is notable because CnuH represents a module that can occur in a CoCoNuT context but is also related to a broader helicase-associated protein family. It’s presence among eukaryotic matches is therefore consistent with conservation of an ancestral helicase-related module. The phylogenetic pattern supports a model in which the helicase-related module diverged between cellular lineages and was incorporated into CoCoNuT architectures in prokaryotes meanwhile. Consistent with this interpretation, MOV10 was recently identified as a eukaryotic homolog of MkoA, a Mokosh-system protein^19^, and MkoA shares a similar helicase domain with CnuH. The euimHMMs annotation likewise identified MOV10 among the eukaryotic matches of CnuH (Fig. 6A, B). Together, these observations support a broader connection between CnuH-associated proteins and conserved eukaryotic helicase-related proteins, although the precise evolutionary relationship among these proteins requires further phylogenetic and functional investigation.

### Potential bacterial provenance of eukaryotic candidate matches

To further explore the evolutionary provenance of eukaryotic candidate matches, we subjected the structural matches identified by Foldseek to a statistical framework for evolutionary hypothesis testing using constrained phylogenetic trees (Fig. 7A), adapted from a recent phylogenomic analysis of eukaryogenesis^24^. For each of the 431 gene-level families, homologous sequences were aligned, trimmed to informative columns and used to infer maximum-likelihood trees; for each eukaryotic clade, the likelihood of every candidate prokaryotic sister clade (up to 12 nearest by topological distance) was evaluated as an expected likelihood weight (ELW) under 10,000 RELL bootstrap replicates^24^. After filtering for taxonomic breadth (eukaryotic clades spanning at least five classes) and assignment confidence (0.4 < ELW < 0.99), 81 families (100 eukaryotic clades) yielded statistically testable ancestry assignments. Nearly all of these clades (97%) span both Amorphea and Diaphoretickes, consistent with their presence early in eukaryotic evolution^55,56^. In 77 of the 81 families, the resolved eukaryotic clades converged on the same prokaryotic source, and the best topology was never rejected by the approximately unbiased test (AU test, p = 0.45–0.99).

**Fig. 7.**
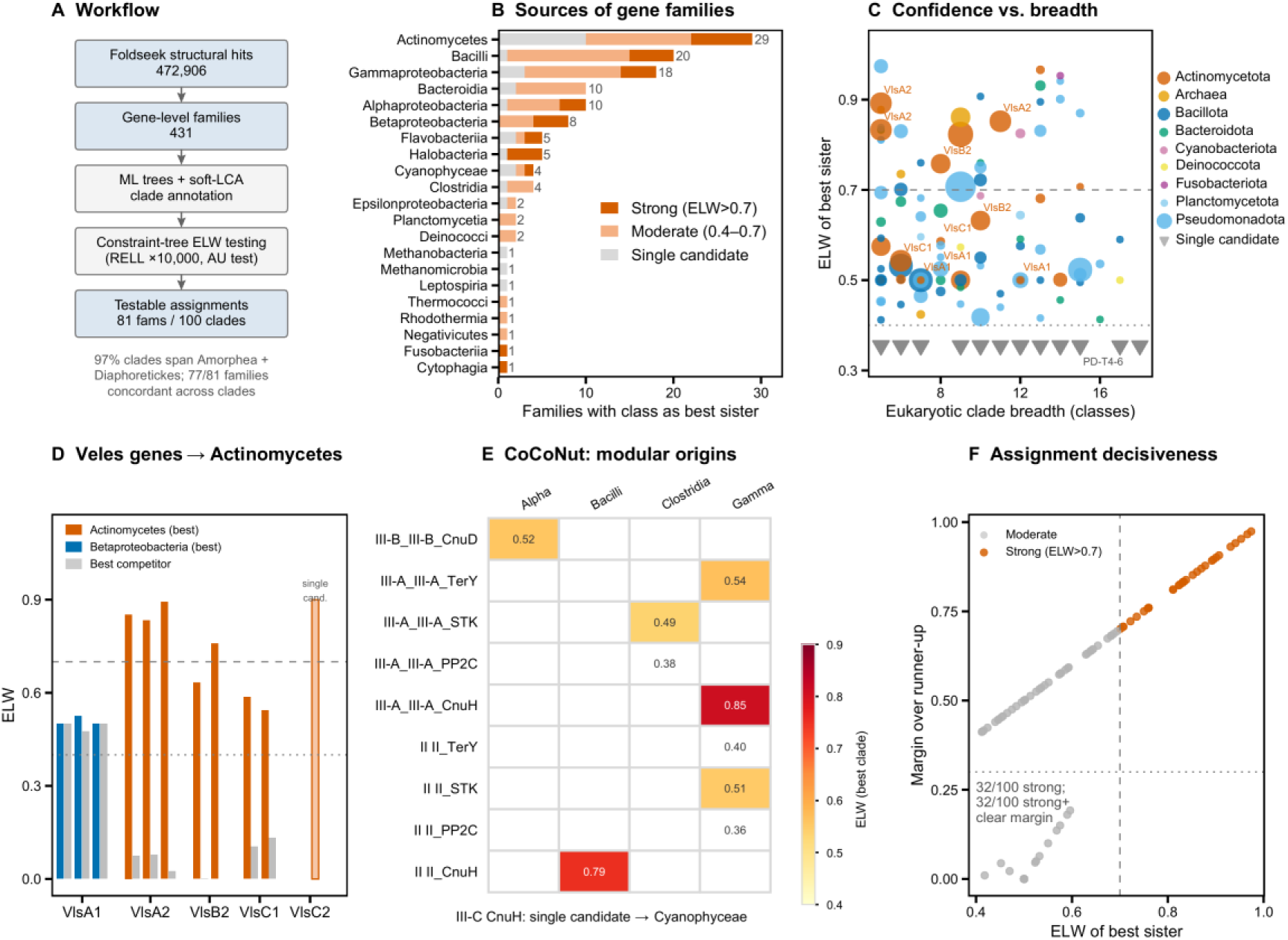
Prokaryotic ancestry of eukaryotic homologous matches. **(A)** Ancestry-inference workflow. Structural matches of eukaryotic protein (Foldseek) were grouped into 431 gene-level families and analyzed by maximum-likelihood phylogenetics followed by evolutionary hypothesis testing on constrained trees (ELW with 10,000 RELL replicates and AU test); 81 families (100 eukaryotic clades) passed breadth and confidence filters, 97% of them spanning both Amorphea and Diaphoretickes. **(B)** Number of gene family–clade assignments for which each prokaryotic class is the best-supported sister clade (testable + single-candidate), split by assignment strength (strong, ELW > 0.7; moderate, 0.4–0.7; hatched, single-candidate families that could not be statistically tested). **(C)** Assignment confidence (ELW of the best sister) versus eukaryotic clade breadth (number of classes); point size scales with prokaryotic clade size and color indicates the phylum of the best sister. Veles assignments are labelled; single-candidate families are shown as triangles below the 0.4 confidence threshold. **(D)** ELW values supporting Actinomycetes (orange) or Betaproteobacteria (blue) as sister clade for each Veles gene across independently resolved eukaryotic clades (bars), with the best competing model shown in grey; VlsC2 had a single candidate (hatched). **(E)** Best-clade ELW values for CoCoNuT subunits (maximum across eukaryotic clades), illustrating modular origins across bacterial classes; the III-C CnuH had a single candidate (Cyanophyceae). **(F)** Assignment decisiveness: margin of the best model over the runner-up versus its ELW; 32/100 assignments are both strong (ELW > 0.7) and clearly separated (margin > 0.3).

The detailed cases further illustrated the modular nature of these relationships (Fig. 7B–D). We found that four of the five Veles gene families trace to the same bacterial source (Fig. 7C, D): VlsA2 was assigned to Actinomycetes with strong support in three independently resolved eukaryotic clades (ELW = 0.83–0.89, versus 0.02–0.08 for the competing Betaproteobacteria model), and VlsB2 (ELW = 0.63–0.76), VlsC1 (ELW = 0.54–0.59) and VlsC2 (single candidate) were likewise linked to Actinomycetes; only VlsA1 showed a weak and unresolved competing association with Betaproteobacteria/Gammaproteobacteria (ELW ≈ 0.5). Together, the core components of eukaryotic Veles homologs showed the strongest affinity to sampled Actinomycetota lineages (Fig. 7C, D). The CoCoNuT system showed a contrasting, modular pattern (Fig. 7E): the CnuH of subtype II was assigned to Bacilli (ELW = 0.58–0.79) whereas that of subtype III-A points to Gammaproteobacteria (ELW = 0.85), and the CnuD deaminase associates with Alphaproteobacteria (ELW = 0.52), suggesting that eukaryotic CoCoNuT homologs was assembled from genes of distinct bacterial provenance. PD-T4-6 homologs, one of the most widespread eukaryotic immune proteins (925 species), had a single sampled prokaryotic sister lineage (Bacilli), suggestive of a Bacillota origin albeit without statistical comparison.

Across all testable gene families, Actinomycetes constituted the best-supported sampled sister (class level) in 29 gene family-clade assignments (19 statistically testable across 23 families, plus 10 single-candidate; Fig. 7B), followed by Bacilli (20), Gammaproteobacteria (18), Alphaproteobacteria (10) and Bacteroidia (10). Actinomycetes also hold the highest mean assignment weight across families (mean aELW = 0.14; Fig. S21). The Actinomycetes contribution is also distinguished by its strength (Fig. 7B, F): 7 of the 19 testable Actinomycete-linked assignments are strongly supported (ELW > 0.7), the highest fraction among major contributors. At phylum level, Pseudomonadota (33 assignments), Bacillota (23) and Actinomycetota (19) together account for 75% of all testable assignments (100), whereas archaeal contributions were rare (4 Halobacteria and 1 Thermococci). Note that ELW assignments identify the closest ‘sampled’ relatives rather than direct donors, and that gene families with sparse prokaryotic sampling (27 gene families with a single candidate clade) remain tentative. Together, these results suggest repeated contributions from diverse microbial lineages, with Actinomycetota (a phylum renowned for antibiotic-mediated antagonism^58^) playing a prominent role.

## Discussion

As a recent study reported^25^, eukaryogenesis is a more gradual scenarios in which the prokaryotic-to-eukaryotic transition was achieved through serial interactions with a diverse range of bacterial partners, leading to substantial gene transfer, with viruses playing a part as mediators. In such scenarios, the acquisition and adaptation of antiviral ability was an important process for eukaryogenesis under the pressure of diverse pre-LECA virosphere^59^. This study provides a structure-guided view of how prokaryotic anti-phage defense proteins relate to the eukaryotic protein repertoire (Fig. 1). The central result is not only the large number of structural matches, but also their broad distribution and heterogeneous evolutionary support obtained after integrating structural, domain, functional and phylogenetic evidence. Across nearly one thousand eukaryotic datasets, structural screening recovered established cross-domain relationships as well as a large set of previously uncharacterized candidates (Fig. 3). Detailed analyses of Veles, PD-T4-6 and CoCoNuT then revealed that evolutionary continuity is often more readily detected at the level of individual protein modules than intact defense systems^3^. Together with the constrained phylogenetic analysis, these findings support a view of eukaryotic immune evolution as a mosaic process in which ancient protein modules can persist, diversify and be recruited into different cellular and defense contexts.

The abundant matches to R–M and CRISPR-associated proteins illustrate such implication (Fig. S3): proteins with low sequence identity can retain moderate structural similarity because ancient folds are repeatedly reused across cellular functions^44–46^. Thus, the scale of the structural signal cannot by itself be interpreted as evidence for widespread common ancestry between prokaryotic defense systems and eukaryotic immunity^14,37,60^. Instead, structural comparison is most informative as a first step that identifies candidates for deeper evolutionary analysis^60^. Domain architecture, conserved residues and phylogenetic organization then provide independent constraints on whether a structural relationship is compatible with shared ancestry. The strong correlation between candidate distributions before and after structural-quality filtering further indicates that this broad pattern is robust considering monomeric structural quality (Fig. S3), but it does not resolve the evolutionary meaning of individual matches. The different evolutionary histories of Veles, PD-T4-6 and CoCoNuT reveal that these relationships cannot be explained by a single evolutionary scenario. Veles components show similar evolutionary histories and retain recognizable structural relationships across life domains, but substantial functional divergence, with many eukaryotic matches associated with non-immune cellular functions (Fig. 4). The key changes involved in the transition between non-immune proteins and immune proteins may hold interesting biological insights and warrant further investigation. PD-T4-6 is linked to a conserved protein scaffold broadly represented among eukaryotic immune-associated proteins (Fig. 5). CoCoNuT further illustrates the diversity of component-level histories^57^: its proteins differ in their phylogenetic organization, consistent with the recruitment of pre-existing protein families into a defense context rather than the uniform conservation of an intact system (Fig. 6). Especially, the association of CnuH with broader helicase-related proteins, including the eukaryotic MOV10-related signal identified in the structural screen^19,44^, show the wide conservation of specific functional domains. Together, these cases suggest that the evolutionary histories of proteins now associated with the same defense system may be substantially older than, and distinct from, the history of the system itself.

These observations support a broader principle: the evolutionary persistence of a protein module can substantially predate the defense architecture in which that module is currently found. The defense-gene clustering analysis provides an independent indication of this modularity, showing that proteins associated with different defense systems can occur within the same sequence-similarity clusters (Fig. 2E)^29,61^. In such a framework, defense systems are not necessarily ancient indivisible units inherited across lineages^32^. Instead, their architectures can be assembled from protein modules with older and sometimes independent evolutionary histories^32^. Once recruited, these modules can undergo lineage-specific duplication, divergence and functional reassignment^3^. This model explains why components of a single contemporary defense system can show discordant phylogenies while retaining recognizable structural relationships, and why eukaryotic counterparts of defense-associated proteins may perform functions that are no longer obviously related to immunity.

The constrained ancestry analysis extends this view beyond the three focal systems. Among gene families passing the phylogenetic breadth and confidence criteria (See Methods), the strongest sampled affinities span several bacterial lineages, including Pseudomonadota, Bacillota and Actinomycetota. At the class level, Actinomycetes contributed the largest number of best-supported sampled sister-group assignments and showed comparatively strong support across the resolved families (Fig. 7). These patterns suggest that candidate links between prokaryotic defense and eukaryotic proteins are phylogenetically heterogeneous rather than traceable to a single bacterial source^24,25^. The component-level results reinforce this interpretation: several Veles-associated proteins show affinities to sampled Actinomycetota, whereas different CoCoNuT components point to different bacterial groups. However, these assignments identify closest sampled relatives, not necessarily the actual donors^25,62,63^, and their distribution may be influenced by taxonomic sampling and the limited resolution of ancient evolutionary relationships^63,64^. Even with these constraints, the recurrence of bacterial affinities across independently resolved eukaryotic clades provides evidence that the structural candidates are not merely an undifferentiated collection of fold-level similarities.

Taken together, our results support a model in which the eukaryotic repertoire of proteins related to prokaryotic anti-phage defense reflects the assembly and subsequent diversification of protein modules with distinct evolutionary histories. Rather than requiring the transfer or inheritance of intact defense systems, this model accommodates the independent evolutionary trajectories of individual components, their recruitment into different cellular contexts and their uneven affinities to microbial lineages. This interpretation remains a model rather than a complete reconstruction of historical gene-transfer events: structural similarity alone cannot establish homology, phylogenetic affinity does not determine transfer direction, and the functions of uncharacterized eukaryotic proteins require further validation. Nevertheless, by combining large-scale structural discovery with component-level and ancestry analyses, this study provides a basis for investigating how proteins associated with microbial defense became incorporated into, and diversified within, eukaryotic biology. This may help us to uncover the vast array of unknown immune mechanisms hidden beneath the tip of the iceberg that we are already familiar with.

## Methods

### Preparation of eukaryotic protein structural database

To capture eukaryotic protein diversity across all major lineages, we downloaded 28,592,259 protein sequences from the EukProt v3^23^ database and predicted their structures using Protenix v2^27^. Protenix is designed for high-accuracy protein structure prediction and has been reported to outperform AlphaFold3^28^ across diverse benchmark sets while using the same training-data cutoff, model scale and inference budget as AlphaFold3. All proteins were modelled as single chains in monomeric mode. Each prediction generated a CIF-format structure together with per-residue pLDDT and pTM scores and a composite ranking score. Proteins exceeding the supported sequence length or containing invalid characters were excluded, resulting in structural models for 23,660,589 of the ∼28 million eukaryotic proteins.

### Preparation of the prokaryotic defense gene database

We downloaded 22,143 bacterial and 799 archaeal reference genomes from the NCBI RefSeq database (release 2026.03.06). Defense systems were annotated using DefenseFinder^29^ v2.0.0 with the defense-finder-models v2.0.2 (parameters: -a --preserve-raw). Only genes belong to complete defense systems were retained for downstream analyses. In total, 431,026 defense genes were identified. Their protein sequences were clustered using MMseqs2^31^ (parameters: --min-seq-id 0.3 -c 0.8 --cov-mode 1 -e 1e-5). Networks of defense-gene HMM profiles were constructed using the R package *ggraph* and visualized in Cytoscape v3.10.4^65^. Structures of the 18,757 representative proteins obtained from clustering were predicted using Protenix^27^. Defense mechanisms were assigned based on the curation of previously characterized defense systems (Supplementary Table 1)^32^.

### Structural alignment and filtering

To identify eukaryotic proteins with structural similarity to prokaryotic defense proteins, we performed an all-against-all structural search using Foldseek^60^ (version 9.427df8a) with GPU-accelerated pre-filtering. Each predicted eukaryotic protein structure was queried against a database of 18,757 representative prokaryotic defense protein structures. Foldseek was run with the default 3Di+AA alignment mode (--alignment-type 2) and an initial E-value threshold of 1.0 during pre-filtering. Raw alignments were converted to tabular format using the convertalis command.

To retain confident structural matches, alignments were retained if the E-value was ≤ 1e-5, the coverage of the prokaryotic target (tcov) was ≥ 0.7, and the alignment TM-score (alntmscore) was ≥ 0.5. These thresholds were selected to balance sensitivity and specificity, ensuring that only structurally meaningful matches were retained^37,60^. For each alignment, Foldseek reported sequence identity, alignment length, query and target coverage, TM-scores (qtmscore, ttmscore, and alntmscore), and structural-alphabet LDDT. For each eukaryotic query protein, only the hit with the highest alntmscore was retained for downstream analyses.

### Domain annotation, motifs conservation and structural comparison

The domains of selected prokaryotic defense proteins (VlsA, VlsB, VlsC, PD-T4-6, TerY, PP2C, STK, and CnuH) and their corresponding eukaryotic proteins were annotated using NCBI batch CD-search against the Conserved Domain Database (CDD)^66^. Multiple sequence alignments (MSAs) of these proteins were generated separately using MAFFT (L-INS-I mode)^67^ and visualized with WebLogo3^68^. Structural comparisons between prokaryotic defense proteins and their corresponding eukaryotic proteins were performed using ChimeraX Matchmaker^69^.

### Functional annotation based on both sequence and structure methods

The sequences corresponding to all retained eukaryotic query structures were extracted and searched against curated HMM profiles representing innate immune proteins from major eukaryotic lineages, including vertebrates and plants^2^. The 7,721 profile set comprised HMMs from InnateDB^70^, the Plant Resistance Genes database (PRGd) v4.0^71^, and associated literatures^2^. Searches were performed using hmmsearch v3.4 (hmmer.org) with the cutoff threshold (E-value 1e-5), and the best hit was retained for each eukaryotic protein. Ensembl gene identifiers (ENSG IDs) were converted to human-readable gene symbol using the R packages AnnotationDbi and org.Hs.eg.db.

For eukaryotic proteins matching VlsA, VlsB or VlsC that had a low annotation rate based on the curated eukaryotic HMM profiles, we performed additional functional annotation using eggNOG-mapper v2.1.12^72^ with eggNOG DB v5.0.2^73^ (parameters: -m diamond --evalue 0.00001 --score 60 --pident 40 --query_cover 80 --subject_cover 80 --itype proteins --tax_scope auto --target_orthologs all). To enhance annotation proportion, we further performed structure-based annotation using Foldseek^60^ (easy-search) against the PDB100 database^74^. PDB100 is a redundancy-reduced, cluster-based structural database derived from the Protein Data Bank (PDB), in which protein chains are clustered using Foldseek (-c 0.95 --min-seq-id 1.0) and representative structures are linked to their corresponding clusters. Best hits were retained using an E-value < 1e-5, query coverage > 0.7 and alignment TM-score > 0.5. Gene names for PDB entries were obtained by batch queries to the RCSB GraphQL API and the UniProt REST accessions endpoint. When an entity mapped to multiple UniProt accessions, the corresponding gene names were concatenated with commas. For entities lacking a UniProt-derived protein name, the pdbx_description field was used as a fallback.

### Phylogenetic analyses

Phylogenetic analyses were based primarily on the PhylomeDB pipeline, with slight modifications following previous studies^8,25,75^. Specifically, prokaryotic defense proteins and selected corresponding eukaryotic proteins were combined for phylogenetic inference. First, consensus alignments were generated using MergeAlign v3^76^ from alignments produced by three different alignment programs: MAFFT v7.3.10^67^, MUSCLE v5.3^77^, and Kalign v3.6.0^78^ in both forward and reverse orientations. The resulting alignments were trimmed using trimAl v1.5.rev1^79^ with the -gappyout option. Finally, maximum likelihood trees were inferred using IQ-TREE v3.1.3^80^ with the following parameters: -m MFP --madd LG4X, LG4M, LG + C10 + R4, LG + C20 + R4, LG + C30 + R4, LG + C40 + R4 --safe -B 1000 --bnni --alrt 1000 --boot-trees --wbtl, following previous study^25^.

To validate and benchmark the inferred phylogenetic relationships, we additionally compared alternative tree-building approaches. First, we used the robust-phy parameter^81^ (--robust-phy 0.9) in IQ-TREE instead of pre-trimming the MSAs for phylogenetic inference. This approach dynamically identifies and removes poorly informative sites during tree inference without relying on an initial tree, thereby allowing the filtered sites to vary as tree topology and branch lengths are estimated^81^. Second, we inferred structure-based phylogenetic trees using Foldtree^48^. In this approach, Foldseek was used to compare protein structures and generate pairwise distance matrices for tree construction. Foldtree generates three trees based on the Foldtree/Fident, LDDT and TM metrics. Trees were rooted using minimal ancestor deviation (MAD)^82^ and evaluated using ultrametricity and taxonomic congruence metrics. All phylogenetic trees were visualized using ChiPlot (https://chiplot.online/).

To reduce potential bias arising from large differences in the numbers of prokaryotic and eukaryotic sequences, we applied two levels of filtering to select eukaryotic proteins for phylogenetic inference. Gene-specific filtering thresholds are provided in Supplementary Table 2.

### Phylogenetic ancestry inference of eukaryotic candidate matches

#### Structural homology data

Eukaryotic matches were identified by structural comparison against prokaryotic defense-system proteins as described above. Briefly, predicted structures of eukaryotic proteins from 993 eukaryotic species (EukProt v.3 resource)^23^ were searched against a database of prokaryotic defense genes annotated with DefenseFinder^29^. Foldseek hits were further filtered at prob ≥ 0.8, alignment TM-score ≥ 0.5 and query/target coverage ≥ 0.3, yielding 472,906 accepted hits from 496,084 reported alignments.

#### Gene family definition and sequence retrieval

Gene families were defined at the gene level from DefenseFinder annotations. Profile names were normalized by stripping profile tags (__FAM_n suffixes, .einsi_trimmed extensions and trailing profile indices), so that multiple HMM profiles of the same gene (e.g. RM__Type_I_MTases_FAM_3 and RM__Type_I_MTases_FAM_1) were merged into one family (e.g. RM_Type_I_MTases). Each family comprised the eukaryotic query proteins and the corresponding prokaryotic defense genes; to increase prokaryotic sampling beyond the Foldseek hits, all additional prokaryotic genes assigned to the same normalized gene name were included. Gene identifiers were reconciled across resources by accession extraction and prefix/suffix normalization; identical protein sequences within a family were deduplicated. This procedure yielded 431 gene-level families.

#### Taxonomic annotation

Eukaryotic sequences were labelled from the UniEuk taxonomy of EukProt (falling back to deeper levels when unassigned), with UniEuk supergroups (Amorphea, Diaphoretickes, etc.) retained for breadth filtering. Prokaryotic sequences were labelled at class level (falling back to phylum when class was unavailable) from the NCBI assembly metadata accompanying the defense-gene database.

#### Taxonomy-balanced subsampling

To keep phylogenetic computation tractable while maximizing taxonomic diversity, each family was subsampled to at most 30 eukaryotic and 70 prokaryotic sequences^24^: sequences were first clustered with MMseqs2 (95% identity, 90% coverage) and representatives were then drawn by round-robin selection across taxonomic labels, preferentially retaining rare labels.

#### Alignment and trimming

Sequences were aligned with MUSCLE v5.1^77^. Alignment columns were retained if their Shannon information content exceeded 0.15 bits (log2(20) − column entropy) and at least 50% of sequences were non-gap, following Tobiasson et al^24^.

#### Master trees

Maximum-likelihood trees were inferred with IQ-TREE2 v2.3.5^80^ under model selection restricted to LG and Q.pfam matrices with 4–12 rate categories (-m MFP -mset LG,Q.pfam --cmin 4 --cmax 12) according to the consistently produced highest ranking log-likelihoods from above focused phylogenetic analyses and reference^24^, with 1,000 ultrafast bootstrap replicates and -bnni correction.

#### Tree processing and clade annotation

Trees were midpoint-rooted and stem lengths were screened for outliers by fitting a three-parameter log-normal distribution; stems outside the 0–99th percentile range were pruned, refusing to crop when more than 30% of leaves would be removed^24^. Near-monophyletic clades were annotated with an iterative soft-LCA procedure in which candidate clades are scored by purity × scope (fraction of the label’s leaves recovered), requiring ≥5 leaves and >0.8 purity for eukaryotic clades and ≥3 leaves and >0.8 purity for prokaryotic clades; nested clades were excluded, and at most three eukaryotic clades (the largest) were analyzed per gene family.

#### Evolutionary hypothesis testing with constraint trees

For each eukaryotic clade, up to 12 nearest prokaryotic clades (by topological distance) were tested as candidate sister groups. For each candidate, a bipartition constraint tree was constructed enforcing monophyly of (i) the eukaryotic representatives (up to 10) plus the candidate sister clade and (ii) the remaining prokaryotic clade leaves, and the corresponding sliced alignment was re-analysed with IQ-TREE2 under the master-tree model with 1,000 ultrafast bootstraps (-g). The resulting forest was then compared with iqtree2 -z using 10,000 RELL bootstrap replicates and the AU test (-n 0 -zb 10000 -au), yielding an expected likelihood weight (ELW)^83^ for each candidate, the confidence weight that the respective prokaryotic clade is the closest sampled sister of the eukaryotic clade.

#### Filtering and summarization

Assignments were retained when the eukaryotic clade spanned ≥5 taxonomic classes and 0.4 < ELW < 0.99; assignments with ELW ≥ 0.99 were discarded because such prokaryotic clades nesting within eukaryotic branches likely reflect post-hoc horizontal transfer^24^. Eukaryotic clades with a single detected candidate were recorded but not statistically tested (single_candidate). Per-family ancestry was summarized by the best-supported sister (maximum ELW) and its margin over the runner-up; global contributions were summarized as the mean ELW (aELW) per prokaryotic class across all testable family–clade units and by best-sister counts.

## Supporting information

Supplementary Informations

## Data Availability

All data support this study are available. The structure resources developed by this study are available at https://eukprot-structure-atlas.dyedplum2.chatgpt.site. The constructed eukaryotic structure resource is available at ModelScope (https://www.modelscope.cn/datasets/yijiezhang/Protenix_gen/). Prokaryotic defense protein structure resource is available at ModelScope (https://www.modelscope.cn/datasets/lyndons/df_ref_str). PDB100 dataset is available at https://foldseek.steineggerlab.workers.dev/pdb100.tar.gz. The curated euimHMM profiles are available at https://github.com/lianmsu/Eukaryotic-structure-guided-homolog-finding. Prokaryotic reference genomes were downloaded at https://www.ncbi.nlm.nih.gov/datasets/genome/?taxon=2&reference_only=true and https://www.ncbi.nlm.nih.gov/datasets/genome/?taxon=2157&reference_only=true.

The Eukprot database is available at https://figshare.com/articles/dataset/TCS_tar_gz/21586065?file=38256648.

## Code Availability

Wrapper scripts supporting all key analyses of this work are available on GitHub (https://github.com/lianmsu/Eukaryotic-structure-guided-homolog-finding).

## Acknowledgements

This work was supported by the National Natural Science Foundation of China (51721006, 92047303, 425B2048, and 624B2115). Support from the High-performance Computing Platform of Peking University is acknowledged.

## Author Contributions

J.R.N. and C.T. designed the research. P.W.L. conducted the bioinformatic and statistical analysis with help of L.D.S., Q.L., Y.J.Z., and C.T.. P.W.L. wrote the manuscript and J.R.N. revised the manuscript. All the authors read and approved the final manuscript.

