## Supplementary Informations for "Ancient protein modules link prokaryotic defense systems to eukaryotic innate immunity"

ǂThese authors contributed equally.

*Corresponding authors:

Cheng Tan (chengtan9907@gmail.com) and Jinren Ni (jinrenni@pku.edu.cn).

### Supplementary Figures

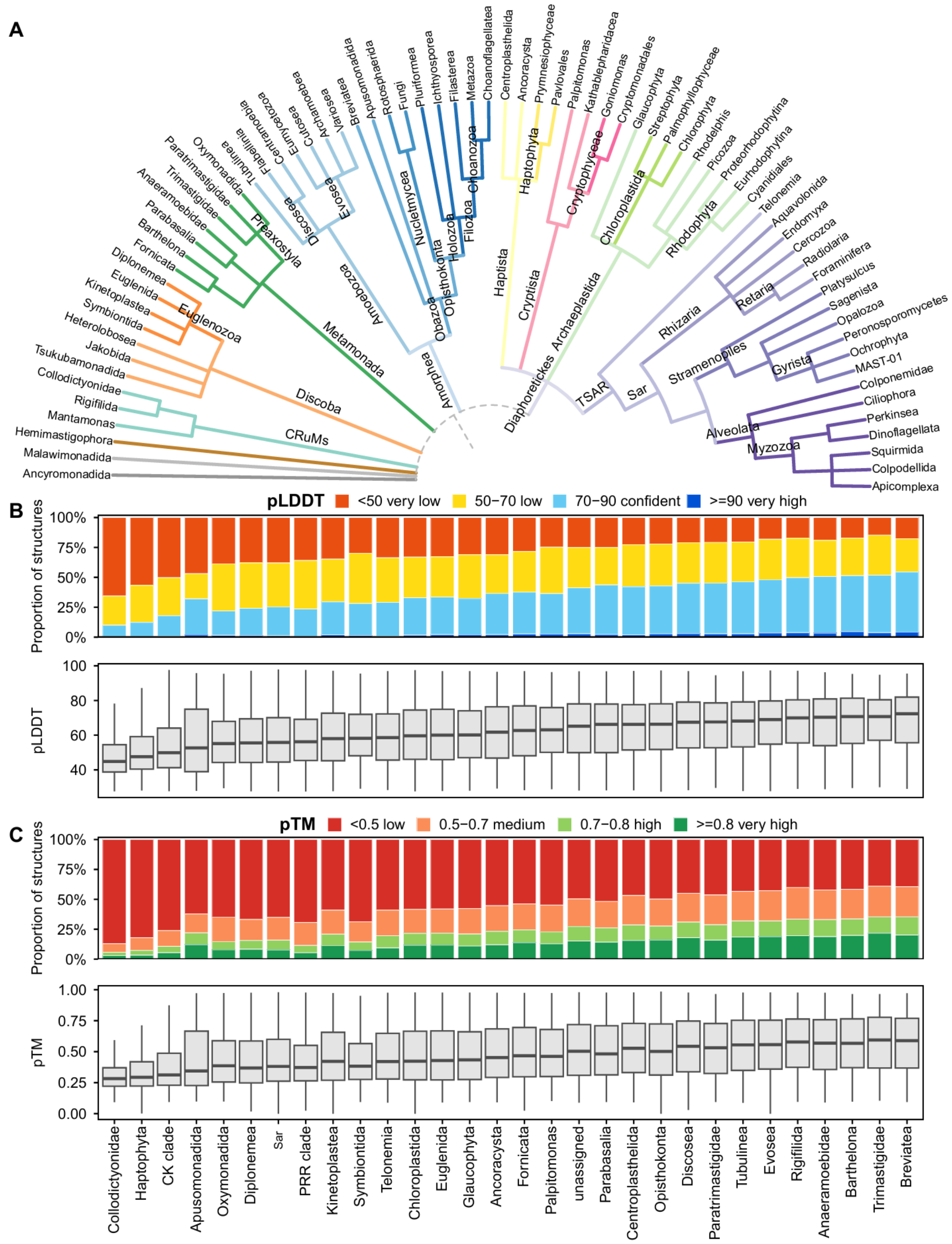


**Fig. S1. Overview of the eukaryotic protein structure quality. (A)** Taxonomic distribution of the EukProt database across the eukaryotic tree of life, based on the UniEuk taxonomy[7,8]. The position of the eukaryotic root (dashed line) remains unresolved. The phylogenetic framework is adapted from the EukProt resource[9]. **(B, C)** Quality metrics of the predicted eukaryotic protein structures, including average predicted Local Distance Difference Test (pLDDT) and predicted TM-score (pTM). Proteins are grouped by eukaryotic lineage.

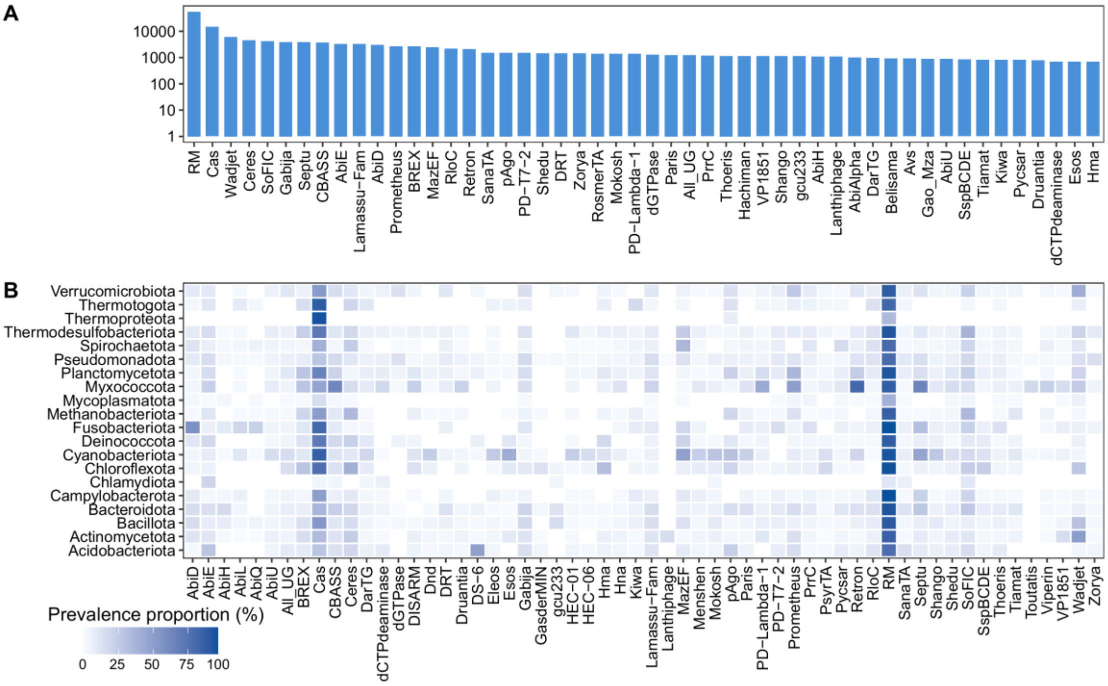


**Fig. S2. Distribution of defense systems annotated in prokaryotic reference genomes. (A)** Number of the top 50 abundant defense system types. **(B)** Proportion of genomes containing each defense system across prokaryotic phyla. Only defense system types detected in >10% of genomes within at least one phylum are shown.

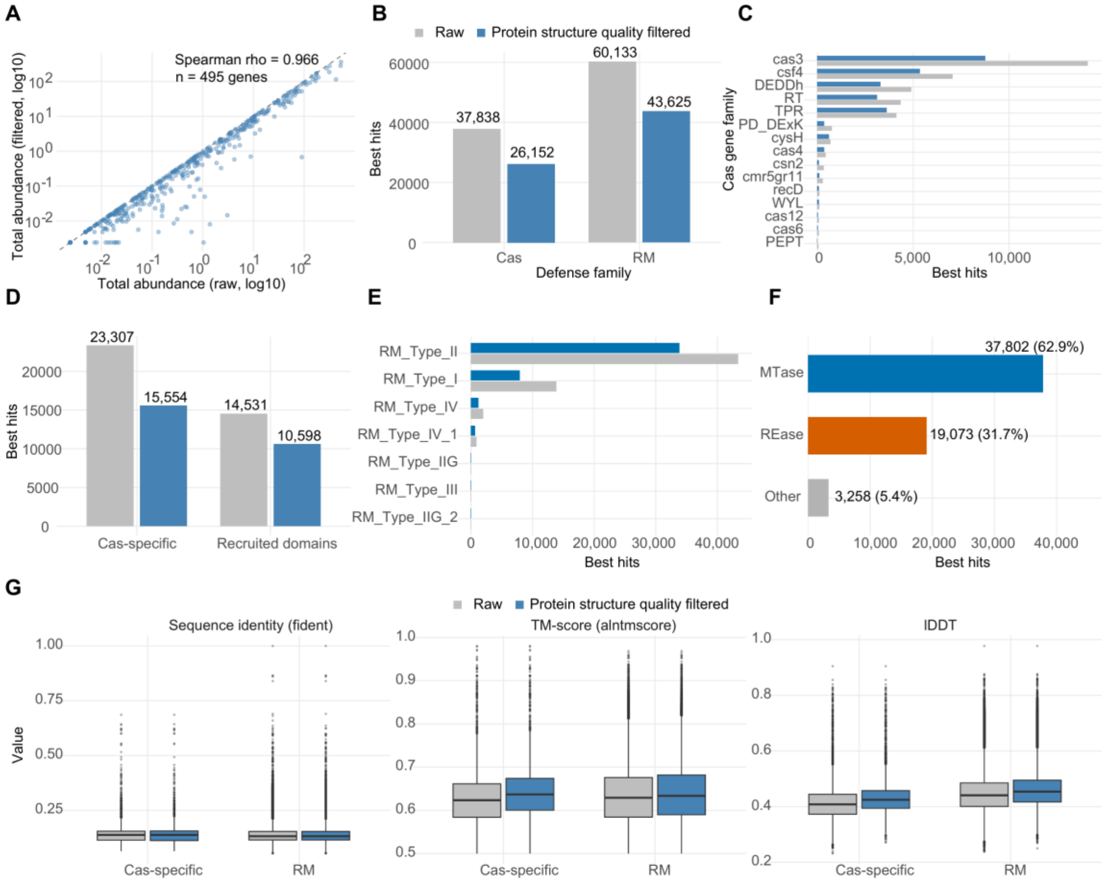



**Fig. S3. Effect of structural-quality filtering on the distribution of eukaryotic matches to prokaryotic defense genes.** **(A)** Scatter plot comparing the total numbers of eukaryotic matches to each defense gene before (raw) and after structural-quality filtering, shown on log10 axes. The dashed line indicates $y = x$ ($n = 495$ genes; Spearman’s $\rho = 0.966$). **(B)** Best-hit counts for R–M and CRISPR–Cas families before and after structural-quality filtering. **(C)** Best-hit counts for the 15 most abundant Cas gene families before and after filtering. **(D)** Comparison of Cas-specific components and potentially recruited generic domains before and after filtering. **(E)** Best-hit counts for the most abundant R–M subtypes before and after filtering. **(F)** Composition of R–M systems by methyltransferases (MTases), restriction endonucleases (REases), and other components. **(G)** Distribution of sequence identity (Fident) and structural similarity (TM-score and LDDT) for R–M and Cas-specific components before and after filtering.

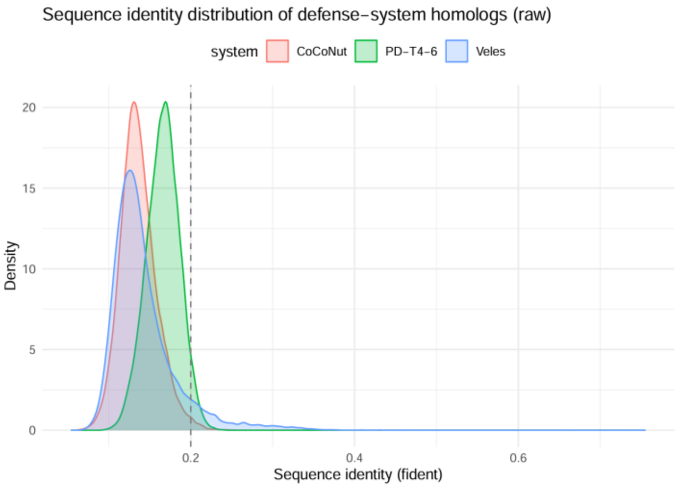


**Fig. S4. The distribution of sequence identity between prokaryotic defense systems (Veles, PD-T4-6, CoCoNuT) and their eukaryotic structural matches.**

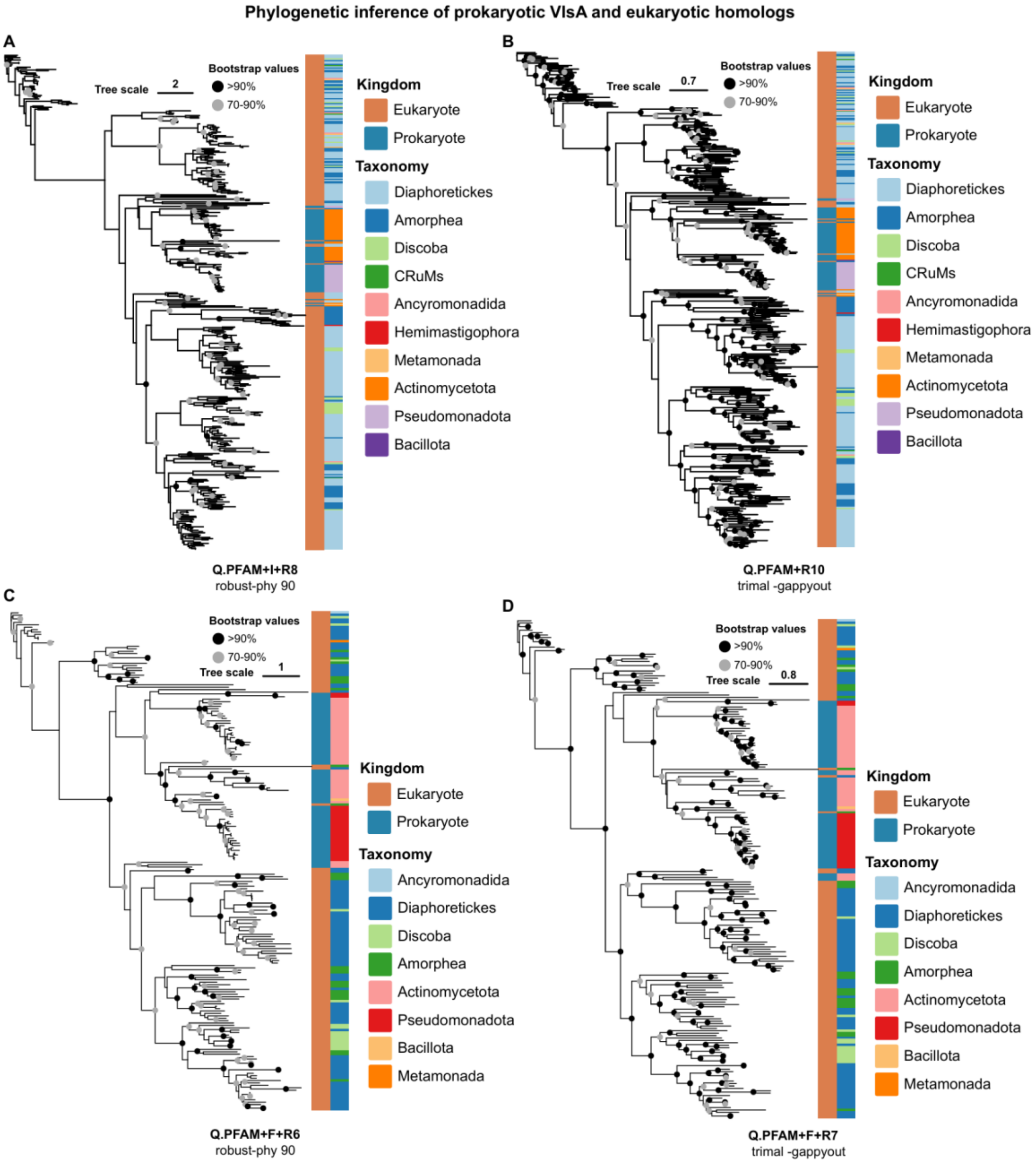


**Fig. S5. Phylogenetic relationships of prokaryotic VlsA and corresponding eukaryotic sequences.** Multiple sequence alignment and phylogenetic inference methods are indicated for each tree, including trimAl and IQ-TREE with the robust-phylogeny option. The best-fit substitution models selected by IQ-TREE ModelFinder Plus (MFP) are also indicated. **(A, B)** Eukaryotic sequences retained after filtering based on local alignment quality, with local distance difference test (LDDT) $\geq 0.6$ and query coverage (qcov) $\geq 0.7$. **(C, D)** Eukaryotic sequences retained after applying more stringent structural-alignment criteria: E-value $\leq$ 1e-5, probability $\geq 0.8$, alignment TM-score (alnTM-score) $\geq 0.8$, LDDT $\geq 0.6$, qcov $\geq 0.9$ and template coverage (tcov) $\geq 0.9$.

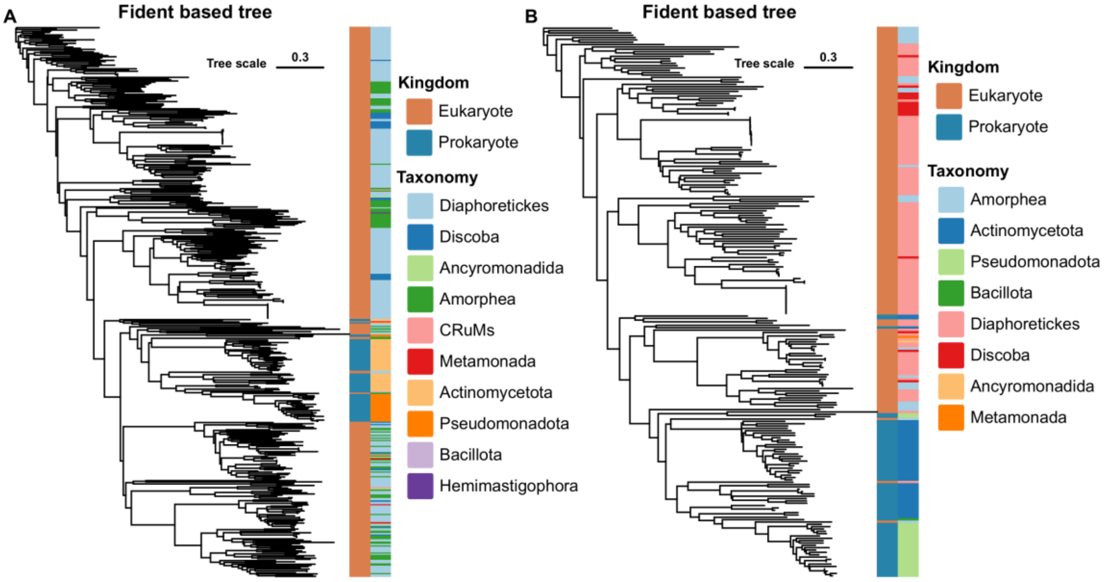


**Fig. S6. Structure-based phylogenetic relationships of prokaryotic VlsA and corresponding eukaryotic sequences.** Distance trees were constructed using neighbor joining (NJ) from all-against-all Foldseek structural-alphabet comparisons. The Foldseek structural alphabet was used to derive Fident, a statistically corrected similarity measure based on structural-alphabet alignments. **(A)** Eukaryotic sequences retained after filtering based on local alignment quality, with local distance difference test (LDDT) $\geq 0.6$ and query coverage (qcov) $\geq 0.7$. **(B)** Eukaryotic sequences retained after applying more stringent structural-alignment criteria: E-value $\leq$ 1e-5, probability $\geq 0.8$, alignment TM-score (alnTM-score) $\geq 0.8$, LDDT $\geq 0.6$, qcov $\geq 0.9$ and template coverage (tcov) $\geq 0.9$.

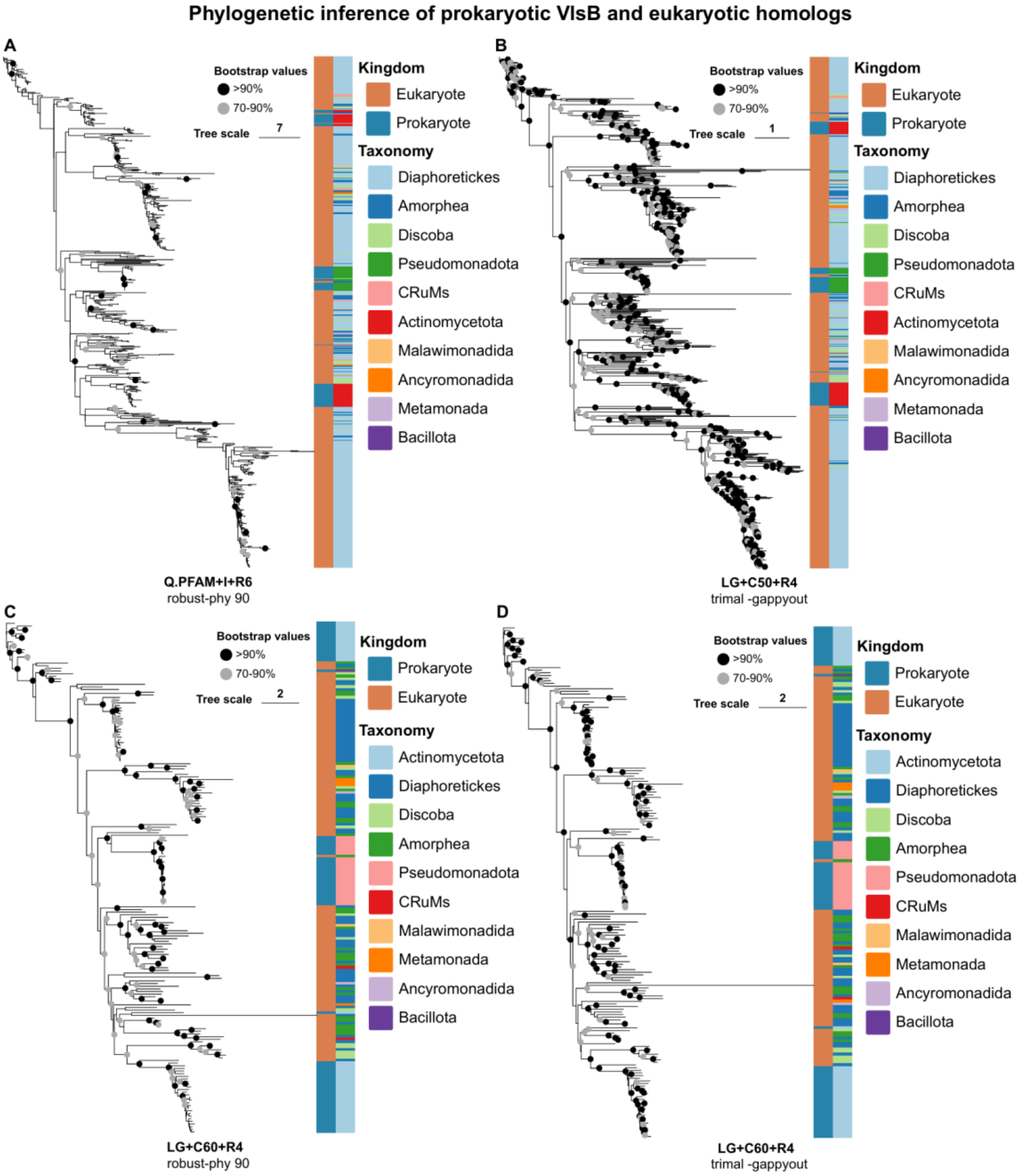


**Fig. S7. Phylogenetic relationships of prokaryotic VlsB genes and corresponding eukaryotic sequences.** Multiple sequence alignment and phylogenetic inference methods are indicated for each tree, including trimAl and IQ-TREE with the robust-phylogeny option. The best-fit substitution models selected by IQ-TREE ModelFinder Plus (MFP) are also indicated. **(A, B)** Eukaryotic sequences retained after filtering based on local alignment quality, with local distance difference test (LDDT) $\geq 0.6$ and query coverage (qcov) $\geq 0.7$. **(C, D)** Eukaryotic sequences retained after applying more stringent structural-alignment criteria: E-value $\leq$ 1e-5, probability $\geq 0.8$, alignment TM-score (alnTM-score) $\geq 0.8$, LDDT $\geq 0.7$, qcov $\geq 0.9$ and template coverage (tcov) $\geq 0.9$.

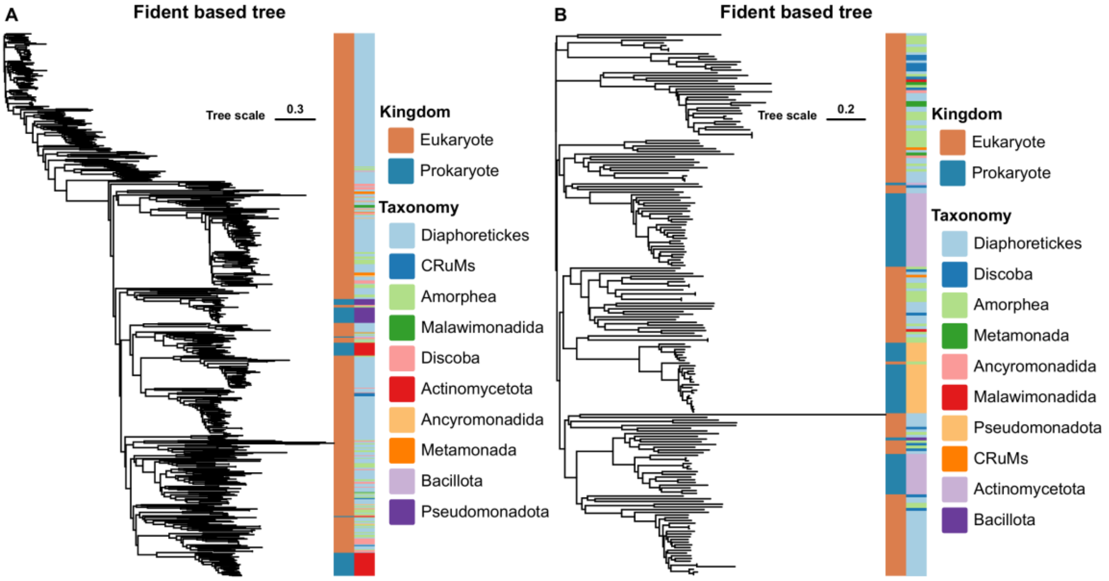


**Fig. S8. Structure-based phylogenetic relationships of prokaryotic VlsB and corresponding eukaryotic sequences.** Distance trees were constructed using neighbor joining (NJ) from all-against-all Foldseek structural-alphabet comparisons. The Foldseek structural alphabet was used to derive Fident, a statistically corrected similarity measure based on structural-alphabet alignments. **(A)** Eukaryotic sequences retained after filtering based on local alignment quality, with local distance difference test (LDDT) $\geq 0.6$ and query coverage (qcov) $\geq 0.7$. **(B)** Eukaryotic sequences retained after applying more stringent structural-alignment criteria: E-value $\leq$ 1e-5, probability $\geq 0.8$, alignment TM-score (alnTM-score) $\geq 0.8$, LDDT $\geq 0.7$, qcov $\geq 0.9$ and template coverage (tcov) $\geq 0.9$.

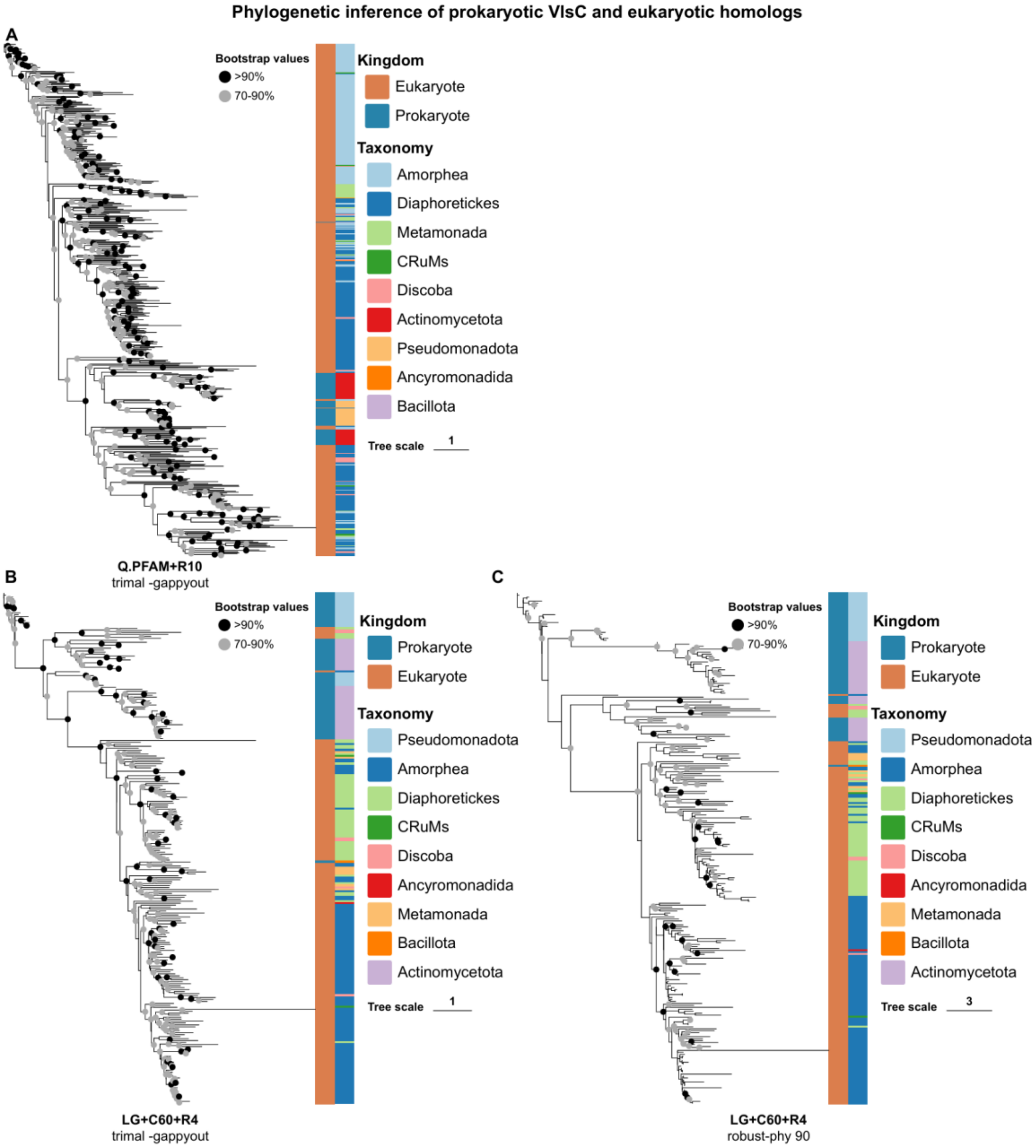


**Fig. S9. Phylogenetic relationships of prokaryotic VlsC and corresponding eukaryotic sequences.** Multiple sequence alignment and phylogenetic inference methods are indicated for each tree, including trimAl and IQ-TREE with the robust-phylogeny option. The best-fit substitution models selected by IQ-TREE ModelFinder Plus (MFP) are also indicated. **(A)** Eukaryotic sequences retained after filtering based on local alignment quality, with local distance difference test (LDDT) $\geq 0.6$ and query coverage (qcov) $\geq 0.7$. **(B, C)** Eukaryotic sequences retained after applying more stringent structural-alignment criteria: E-value $\leq$ 1e-5, probability $\geq 0.8$, alignment TM-score (alnTM-score) $\geq 0.8$, LDDT $\geq 0.7$, qcov $\geq 0.9$ and template coverage (tcov) $\geq 0.9$.

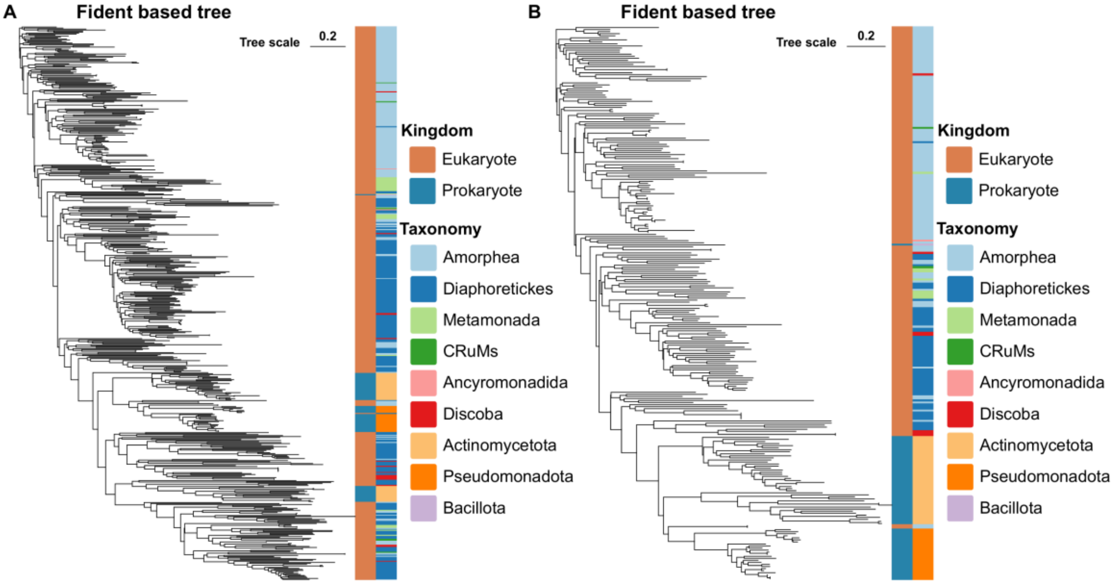



**Fig. S10. Structure-based phylogenetic relationships of prokaryotic VlsC and corresponding eukaryotic sequences.** Distance trees were constructed using neighbor joining (NJ) from all-against-all Foldseek structural-alphabet comparisons. The Foldseek structural alphabet was used to derive Fident, a statistically corrected similarity measure based on structural-alphabet alignments. **(A)** Eukaryotic sequences retained after filtering based on local alignment quality, with local distance difference test (LDDT) $\geq 0.6$ and query coverage (qcov) $\geq 0.7$. **(B)** Eukaryotic sequences retained after applying more stringent structural-alignment criteria: E-value $\leq$ 1e-5, probability $\geq 0.8$, alignment TM-score (alnTM-score) $\geq 0.8$, LDDT $\geq 0.7$, qcov $\geq 0.9$ and template coverage (tcov) $\geq 0.9$.

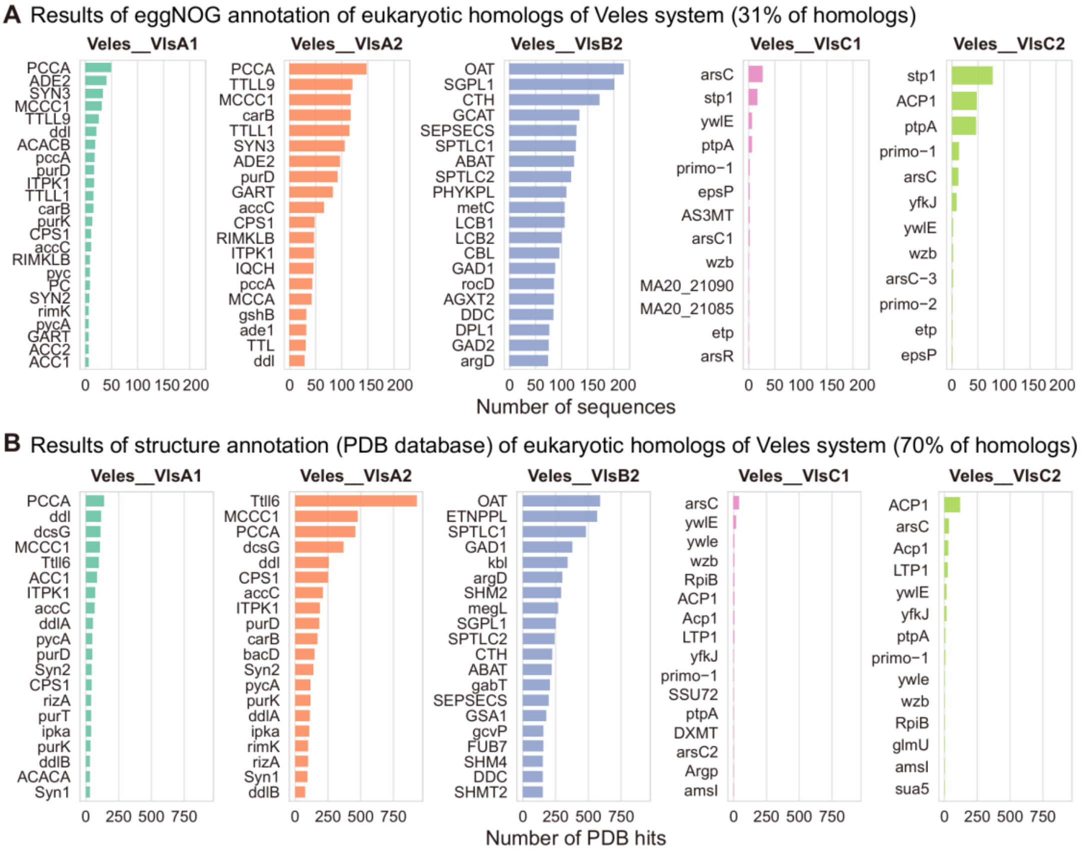


**Fig. S11. Functional annotation of eukaryotic matches of prokaryotic Veles system.** **(A)** Functional annotations based on eggNOG. **(B)** Functional annotations based on structural searches against the PDB database.

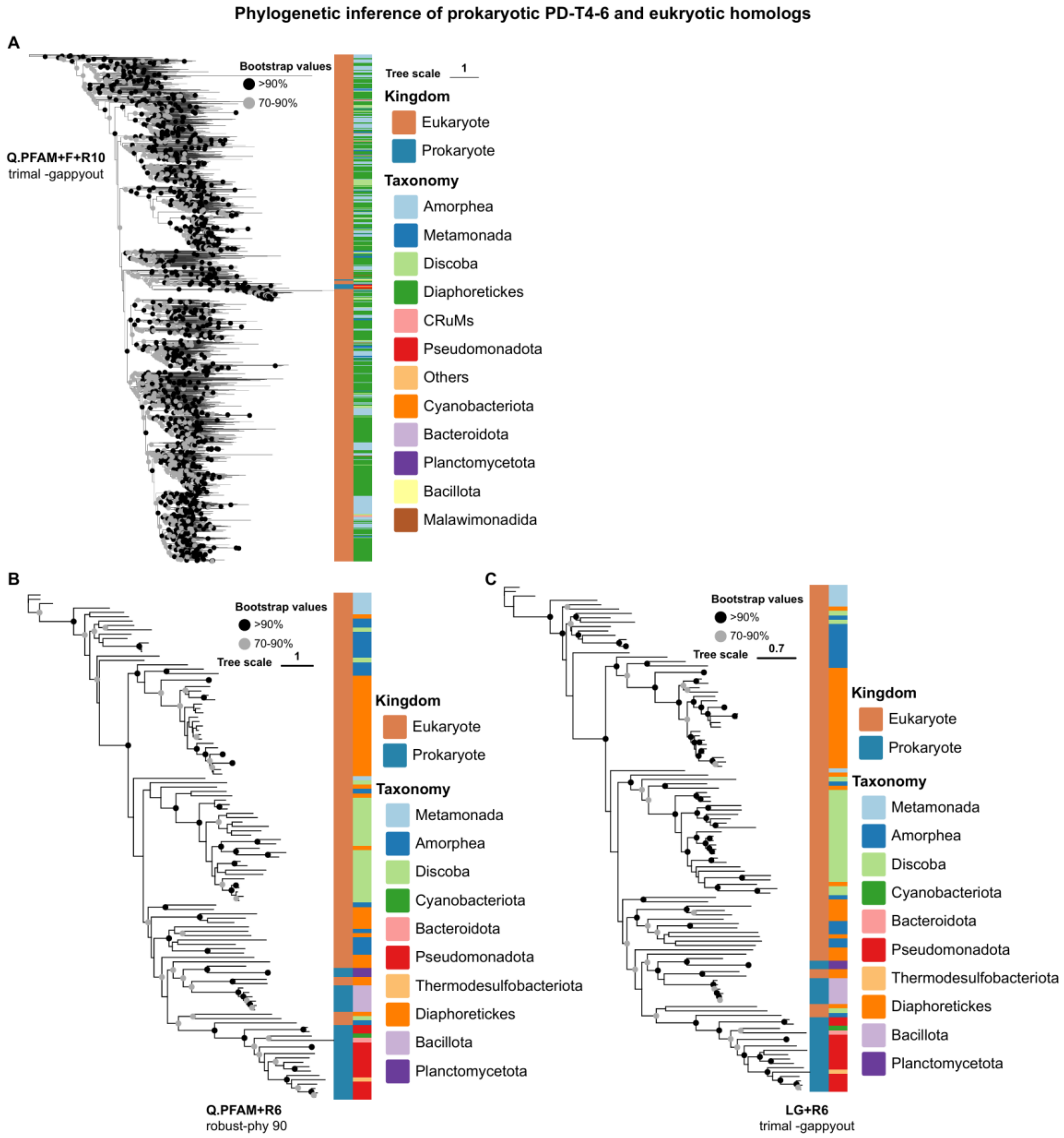


**Fig. S12. Phylogenetic relationships of prokaryotic PD-T4-6 and corresponding eukaryotic sequences.** Multiple sequence alignment and phylogenetic inference methods are indicated for each tree, including trimAl and IQ-TREE with the robust-phylogeny option. The best-fit substitution models selected by IQ-TREE ModelFinder Plus (MFP) are also indicated. **(A)** Eukaryotic sequences retained after filtering based on local alignment quality, with local distance difference test (LDDT) $\geq 0.5$ and query coverage (qcov) $\geq 0.7$. **(B, C)** Eukaryotic sequences retained after applying more stringent structural-alignment criteria: E-value $\leq$ 1e-5, probability $\geq 0.8$, alignment TM-score (alnTM-score) $\geq 0.5$, LDDT $\geq 0.5$, qcov $\geq 0.8$ and template coverage (tcov) $\geq 0.8$.

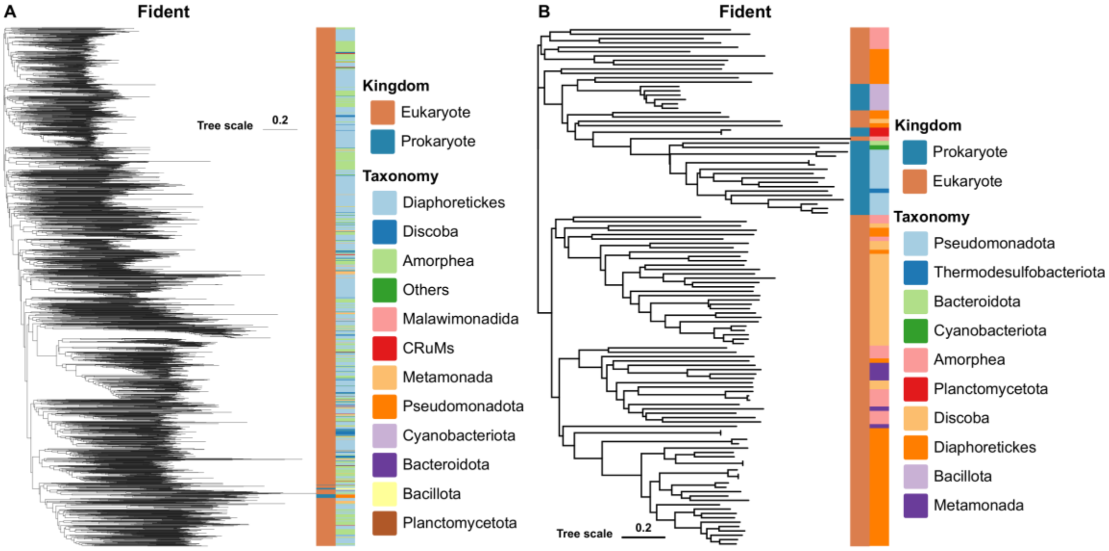


**Fig. S13. Structure-based phylogenetic relationships of prokaryotic PD-T4-6 and corresponding eukaryotic sequences.** Distance trees were constructed using neighbor joining (NJ) from all-against-all Foldseek structural-alphabet comparisons. The Foldseek structural alphabet was used to derive Fident, a statistically corrected similarity measure based on structural-alphabet alignments. **(A)** Eukaryotic sequences retained after filtering based on local alignment quality, with local distance difference test (LDDT) $\geq 0.5$ and query coverage (qcov) $\geq 0.7$. **(B)** Eukaryotic sequences retained after applying more stringent structural-alignment criteria: E-value $\leq$ 1e-5, probability $\geq 0.8$, alignment TM-score (alnTM-score) $\geq 0.5$, LDDT $\geq 0.5$, qcov $\geq 0.8$ and template coverage (tcov) $\geq 0.8$.

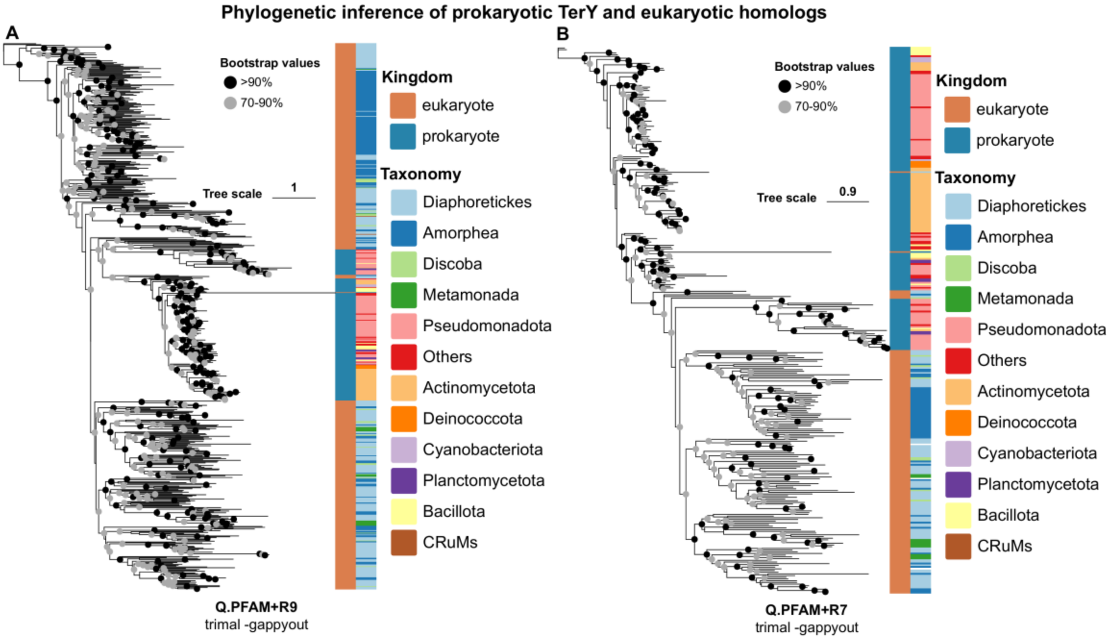


**Fig. S14. Phylogenetic relationships of prokaryotic TerY and corresponding eukaryotic sequences.** Multiple sequence alignment and phylogenetic inference methods are indicated for each tree, including trimAl and IQ-TREE with the robust-phylogeny option. The best-fit substitution models selected by IQ-TREE ModelFinder Plus (MFP) are also indicated. **(A)** Eukaryotic sequences retained after filtering based on local alignment quality, with local distance difference test (LDDT) $\geq 0.5$ and query coverage (qcov) $\geq 0.7$. **(B)** Eukaryotic sequences retained after applying more stringent structural-alignment criteria: E-value $\leq$ 1e-5, probability $\geq 0.7$, alignment TM-score (alnTM-score) $\geq 0.55$, LDDT $\geq 0.55$, qcov $\geq 0.7$ and template coverage (tcov) $\geq 0.7$.

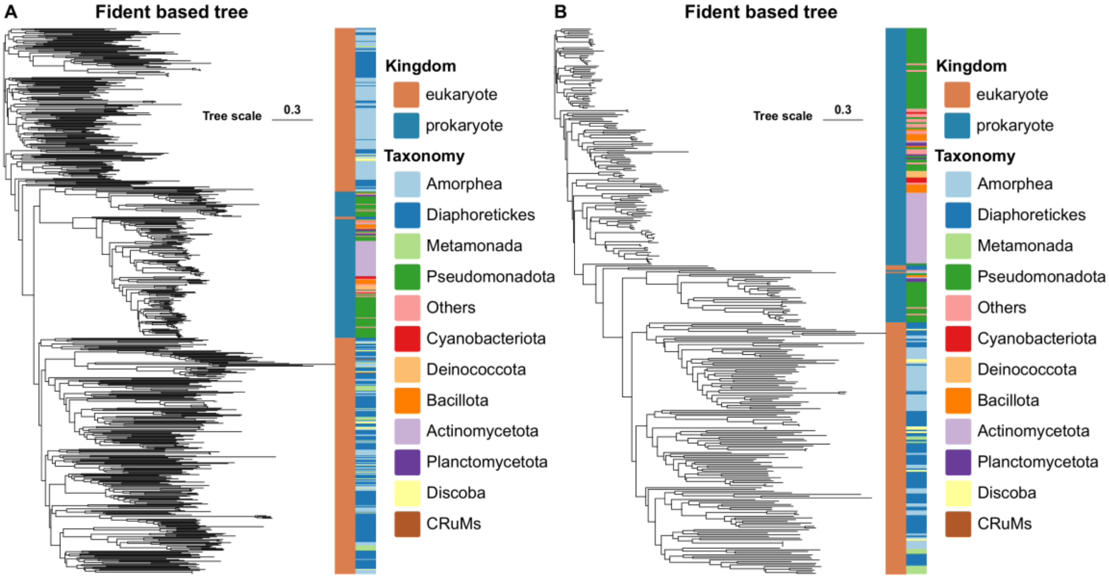


**Fig. S15. Structure-based phylogenetic relationships of prokaryotic TerY and corresponding eukaryotic sequences.** Distance trees were constructed using neighbor joining (NJ) from all-against-all Foldseek structural-alphabet comparisons. The Foldseek structural alphabet was used to derive Fident, a statistically corrected similarity measure based on structural-alphabet alignments. **(A)** Eukaryotic sequences retained after filtering based on local alignment quality, local distance difference test (LDDT) $\geq 0.5$ and query coverage (qcov) $\geq 0.7$. **(B)** Eukaryotic sequences retained after applying more stringent structural-alignment criteria: E-value $\leq$ 1e-5, probability $\geq 0.7$, alignment TM-score (alnTM-score) $\geq 0.55$, LDDT $\geq 0.55$, qcov $\geq 0.7$ and template coverage (tcov) $\geq 0.7$.

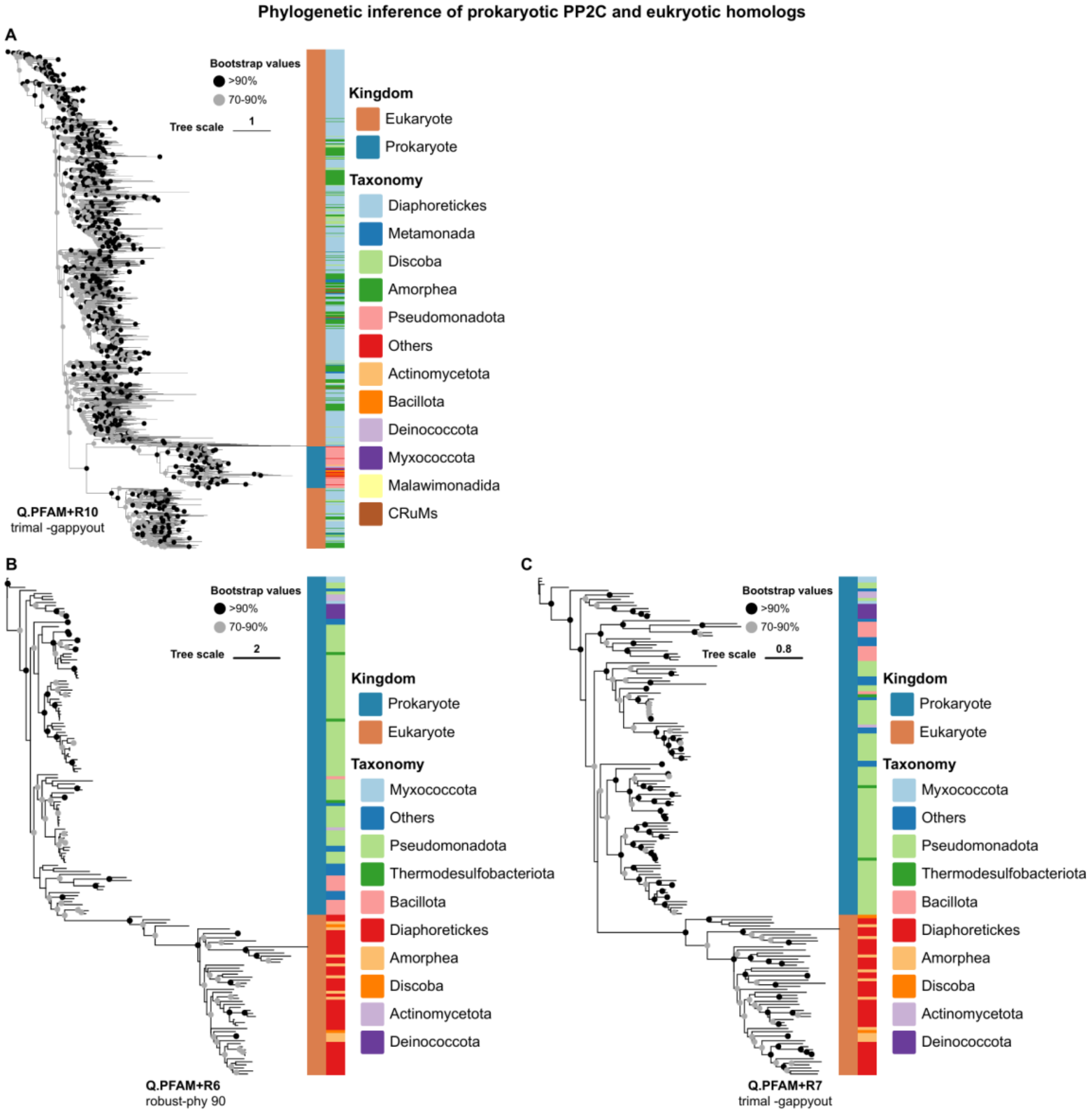


**Fig. S16. Phylogenetic relationships of prokaryotic PP2C and corresponding eukaryotic sequences.** Multiple sequence alignment and phylogenetic inference methods are indicated for each tree, including trimAl and IQ-TREE with the robust-phylogeny option. The best-fit substitution models selected by IQ-TREE ModelFinder Plus (MFP) are also indicated. **(A)** Eukaryotic sequences retained after filtering based on local alignment quality, with local distance difference test (LDDT) $\geq 0.5$ and query coverage (qcov) $\geq 0.7$. **(B, C)** Eukaryotic sequences retained after applying more stringent structural-alignment criteria: E-value $\leq$ 1e-5, probability $\geq 0.7$, alignment TM-score (alnTM-score) $\geq 0.55$, LDDT $\geq 0.55$, qcov $\geq 0.9$ and template coverage (tcov) $\geq 0.9$.

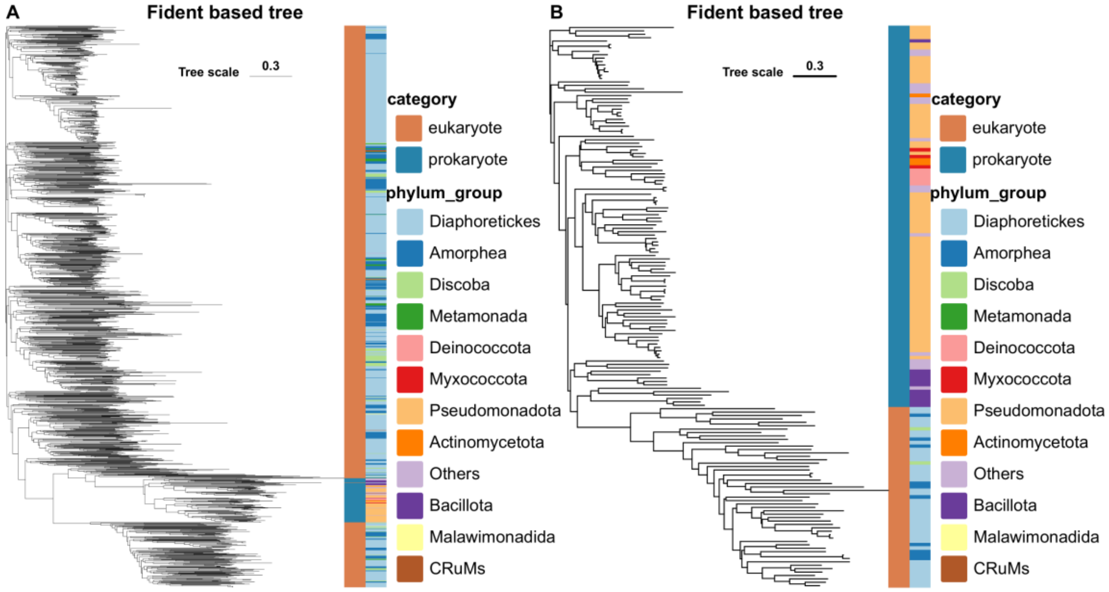


**Fig. S17. Structure-based phylogenetic relationships of prokaryotic PP2C and corresponding eukaryotic sequences.** Distance trees were constructed using neighbor joining (NJ) from all-against-all Foldseek structural-alphabet comparisons. The Foldseek structural alphabet was used to derive Fident, a statistically corrected similarity measure based on structural-alphabet alignments. **(A)** Eukaryotic sequences retained after filtering based on local alignment quality, with local distance difference test (LDDT) $\geq 0.5$ and query coverage (qcov) $\geq 0.7$. **(B)** Eukaryotic sequences retained after applying more stringent structural-alignment criteria: E-value $\leq$ 1e-5, probability $\geq 0.7$, alignment TM-score (alnTM-score) $\geq 0.55$, LDDT $\geq 0.55$, qcov $\geq 0.9$ and template coverage (tcov) $\geq 0.9$.

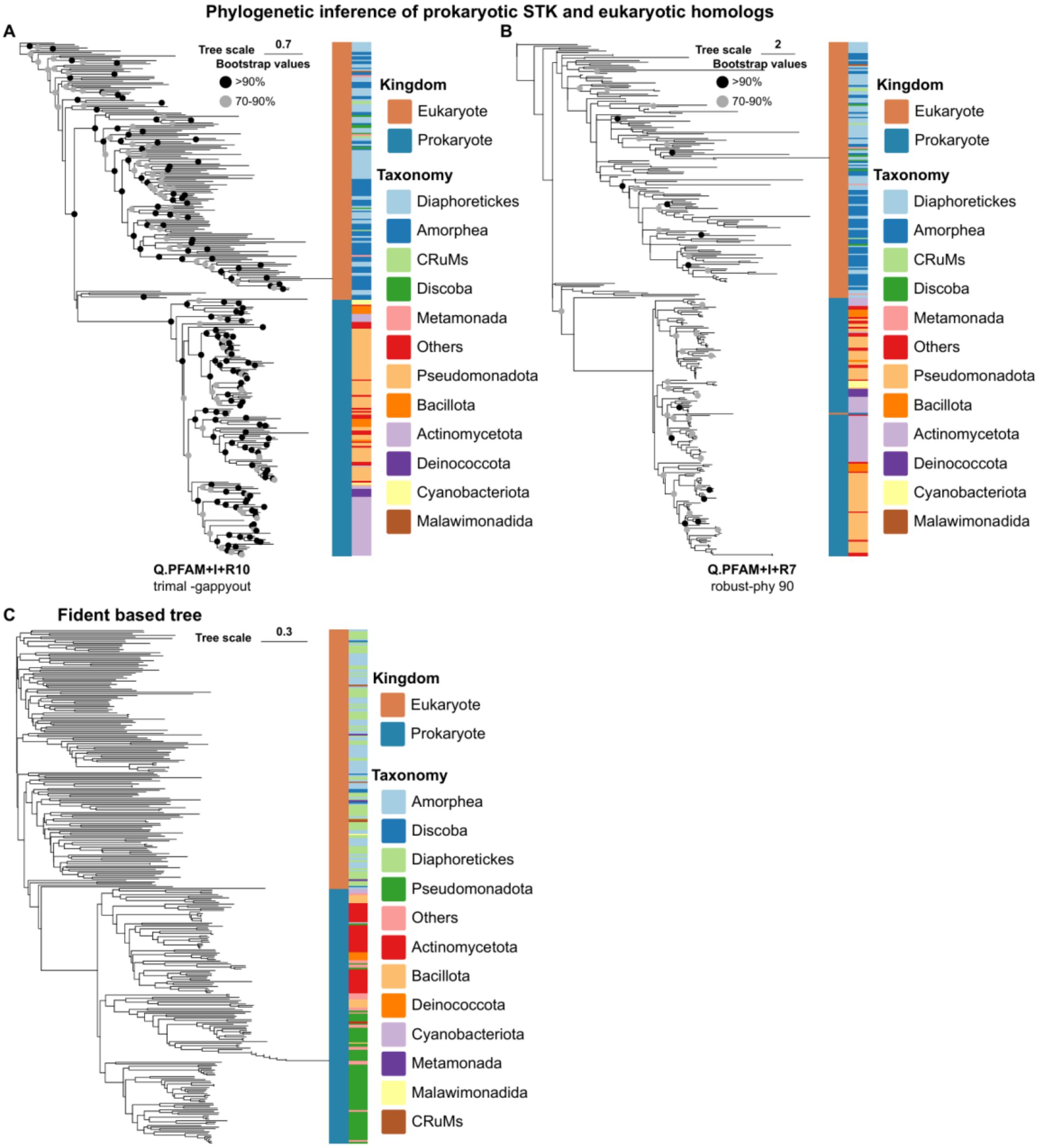


**Fig. S18. Phylogenetic relationships of prokaryotic STK and corresponding eukaryotic sequences. (A, B)** Sequence-based phylogenetic trees. Multiple sequence alignment and phylogenetic inference methods are indicated for each tree, including trimAl and IQ-TREE with the robust-phylogeny option. The best-fit substitution models selected by IQ-TREE ModelFinder Plus (MFP) are also indicated. Eukaryotic sequences were retained after filtering based on local alignment quality, with local distance difference test (LDDT) $\geq 0.5$ and query coverage (qcov) $\geq 0.7$. **(C)** Structure-based phylogenetic tree generated using Foldtree. Eukaryotic sequences were retained for phylogenetic inference after applying stringent structural-alignment criteria: E-value $\leq$ 1e-5, probability $\geq 0.8$, alignment TM-score (alnTM-score) $\geq 0.5$, LDDT $\geq 0.5$, qcov $\geq 0.7$.

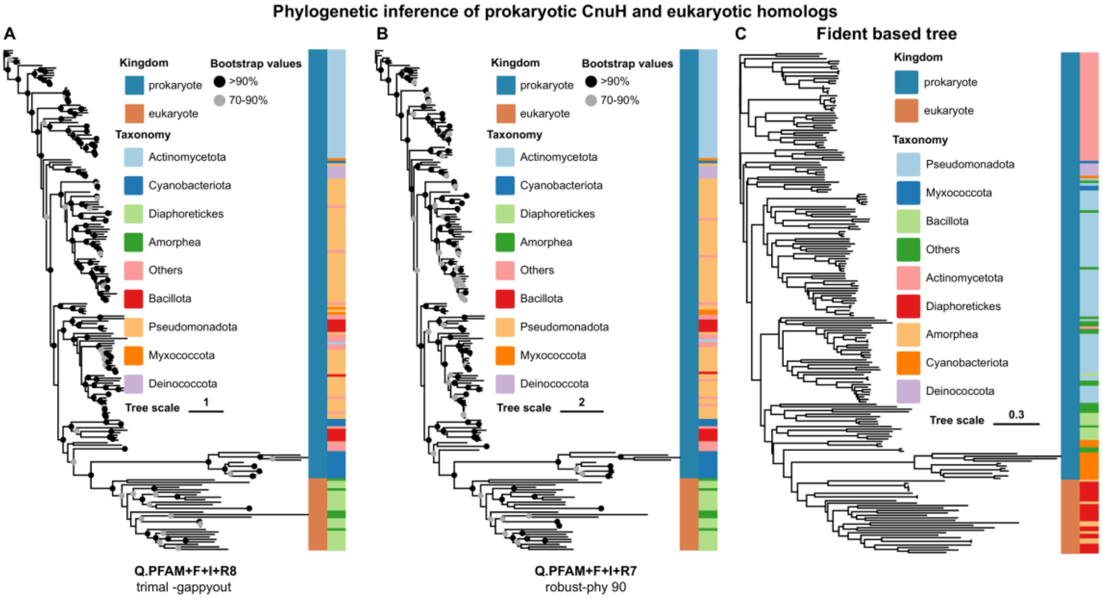


**Fig. S19. Phylogenetic relationships of prokaryotic CnuH and corresponding eukaryotic sequences. (A, B)** Sequence-based phylogenetic trees. Multiple sequence alignment and phylogenetic inference methods are indicated for each tree, including trimAl and IQ-TREE with the robust-phylogeny option. The best-fit substitution models selected by IQ-TREE ModelFinder Plus (MFP) are also indicated. Eukaryotic sequences were retained after filtering based on local alignment quality, with local distance difference test (LDDT) $\geq 0.5$ and query coverage (qcov) $\geq 0.7$. **(C)** Structure-based phylogenetic tree generated using Foldtree. Eukaryotic sequences were retained for phylogenetic inference after applying stringent structural-alignment criteria: E-value $\leq$ 1e-5, probability $\geq 0.8$, alignment TM-score (alnTM-score) $\geq 0.5$, LDDT $\geq 0.5$, qcov $\geq 0.5$ and template coverage (tcov) $\geq 0.5$.

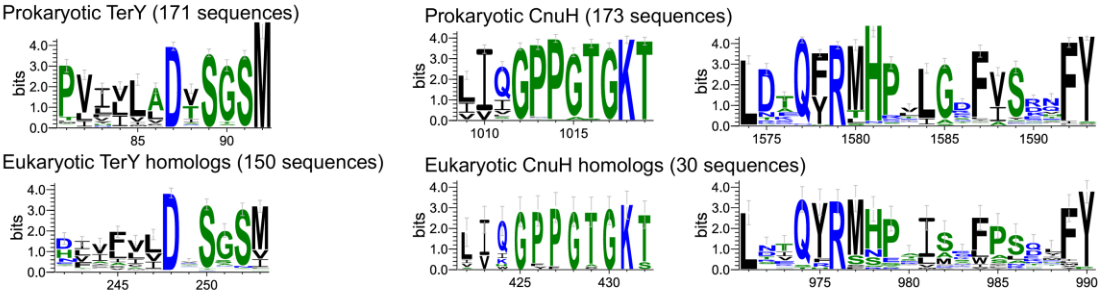


**Fig. S20. Comparison of conserved sequence motifs in TerY- and CnuH-related proteins.**

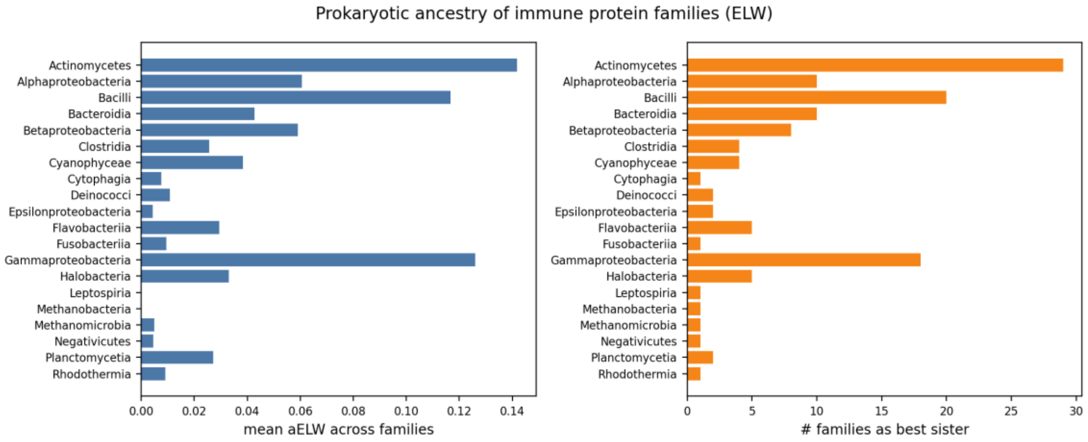


**Fig. S21. Prokaryotic affinities of eukaryotic structural matches.** Left, mean expected likelihood weight (aELW) with which each prokaryotic class is assigned as the sister clade of eukaryotic matches, averaged over all testable gene family–clade units; right, number of gene families for which each class is the best-supported sister. Ancestry assignments were obtained by evolutionary hypothesis testing on constrained phylogenetic trees (see Methods); only assignments with $0.4 < ELW < 0.99$ and eukaryotic clades spanning $\geq 5$ classes were included ($n = 100$ clades, 81 families).

### Supplementary Texts

R–M proteins remained the most abundant candidates after structure-quality filtering (Fig. S3), with 43,625 of 60,133 matches retained (72.5%). Their relative contribution increased slightly from 12.1% to 12.8% of all candidate matches after filtering. Methyltransferases were the dominant R–M component, accounting for 37,802 matches (62.9% of R–M matches, Fig. S3F). CRISPR–Cas proteins contributed 23,307 candidates when the analysis was restricted to Cas-specific components. We applied this restriction because CRISPR–Cas loci frequently recruit proteins containing domains that also occur in other cellular functions. Thus, we excluded 14,531 matches to potentially co-opted accessory proteins, including DEDDh 3′–5′ exonucleases, reverse transcriptases, TPR-repeat proteins and PD-(D/E)XK nucleases, and retained Cas-specific components comprising Cas1–Cas12 proteins and CRISPR-associated auxiliary proteins such as Csf4, CysH, Csn2 and Csm/Cmr/Cse/Csx subunits. Of the 23,307 Cas-specific candidates, 15,554 (66.7%) remained after structure-quality filtering, representing 4.7% of all candidate matches. Cas3 was the dominant component, contributing 14,137 candidates (60.7%), including 10,113 assigned to the Cas3_I_5 profile, and remained dominant after filtering (8,782 of 15,554; 56.5%).

The persistence of abundant R–M and Cas candidates (Fig. S3) warrants caution in interpreting these matches as evidence of cross-domain common ancestry, because neither system is thought to share a prokaryote–eukaryote common ancestry or evolutionary origin[1]. Although these systems are widespread in prokaryotes[2], some of their component proteins contain ancient structural domains that have been independently recruited across diverse protein families and cellular functions, including Rossmann-like methyltransferase folds[3], HNH/His-Me nuclease folds[4], and Snf2-family helicase domain[5,6]. Consistent with this interpretation, the R–M and Cas candidates showed very low sequence similarity (median approximately 13–14%, with >90% below 20%, Fig. S3G) despite moderate structural similarity (median TM-score approximately 0.63). These patterns are therefore compatible with fold-level similarity that may reflect shared ancient structural modules or convergence rather than direct evolutionary homology. Importantly, similar matches were observed among both higher- and lower-confidence structural models, indicating that structure-quality filtering alone cannot resolve this ambiguity (Fig. S3B–E). These observations reinforce the need to integrate structural similarity with sequence conservation, domain architecture, conserved residues and phylogenetic evidence when inferring evolutionary relationships.
